# Deep, shaded, and vegetated ponds favour tall-finned tadpoles in an Amazonian metacommunity

**DOI:** 10.64898/2026.12.18.775302

**Authors:** Diogo B. Provete, Reysi J. Pegorini, Marcelo Menin, Denise de C. Rossa-Feres, Michel V. Garey

**Affiliations:** Instituto de Biociências, Universidade Federal de Mato Grosso do Sul (UFMS), Campo Grande, MS, Brazil; Gothenburg Global Biodiversity Centre, Box 100, SE 405 30 Gothenburg, Sweden; Departamento de Biologia, Instituto de Ciências Biológicas, Universidade Federal do Amazonas (UFAM), Manaus, AM, Brazil; Instituto Federal de Educação, Ciência e Tecnologia do Rio de Janeiro (IFRJ), Campus Arraial do Cabo, 28930-000, Arraial do Cabo, RJ, Brazil; Departamento de Ciências Biológicas, Universidade Estadual Paulista “Júlio de Mesquita Filho” (UNESP), São José do Rio Preto, SP, Brazil; Instituto Latino-Americano de Ciências da Vida e da Natureza, Universidade Federal da Integração Latino-Americana (UNILA), Foz do Iguaçu, PR, Brazil

**Keywords:** closeness centrality, fourth-corner, functional traits, JSDM, species sorting

## Abstract

1. Trait-based metacommunity ecology has traditionally described community assembly through variation partitions among environmental and spatial components, yet such metacommunity-wide partitions can obscure how individual species and local communities contribute to assembly. Joint species distribution models (JSDMs) operationalise this internal structure view, but they have rarely been combined with functional traits and graph-based connectivity in a single analysis, particularly in species-poor tropical lentic systems, where the contrast between metacommunity mean and per-species signals is most informative.
2. Here, we analysed an Amazonian *terra firme* tadpole metacommunity (28 forest ponds, 11 species) using a trait-based JSDM that integrated pond-network connectivity (a graph-theoretic closeness centrality computed at the optimal linkage distance) alongside local environmental predictors, and that simultaneously quantified the trait-environment interaction and the residual biotic structure on the latent variables.
3. Body shape varied systematically with pond depth: species reaching higher abundances in deeper ponds tended to have taller ventral fins and lower, narrower caudal musculature. The same shape axis also modulated the responses to pond closeness centrality, marginal vegetation, and canopy cover, so that seven of the 12 trait-environment interactions had 95% confidence intervals that excluded zero. Community trait space was indistinguishable from a random subsample of the regional species pool.
4. Per-species variance partitioning revealed pronounced internal structure: three of the 11 species were environmentally driven (less than 5% of their explained variance attributed to the latent variable), five were latent-variable driven (more than 70%), and the remaining three were intermediate. After controlling for fixed effects, residual species-by-species correlations split the species into two groups with opposite responses to the latent variable. Model residuals showed no spatial autocorrelation.
5. Our results support a layered metacommunity model in which pond depth, canopy cover, and marginal vegetation filter viable tadpole body-shape combinations, while adult dispersal and connectivity constrain access to those combinations, and phenotypic plasticity likely shapes how species express morphology after arrival. Future work integrating intraspecific morphometric variability, multi-year sampling, and adult habitat-choice data is needed to fully partition the layers of metacommunity assembly in tropical pondscapes. Understanding the effects of individual species and local communities is important because species do not respond uniformly to environmental features (Iop *et al*. 2024). For example, an overall metacommunity pattern may be driven disproportionately by a few highly responsive species (Leibold & Chase 2018). Moreover, even within a metacommunity, local communities may be structured by different assembly mechanisms. Thus, an analysis of the internal structure of metacommunities allows us to distinguish generalised responses from context-dependent ones, because it provides a per species account of how environment, traits, dispersal, and biotic associations jointly shape distributions (Ovaskainen & Abrego 2020). Joint Species Distribution Models (JSDMs) now make that internal structure estimable, because they model each species’ environmental response, its residual co-distribution with others, and spatial structure within a single likelihood (Warton *et al*. 2015; Ovaskainen & Abrego 2020; Tikhonov *et al*. 2020). As a result, the assembly signal can be interpreted species by species rather than as a single community-level average (Poggiato *et al*. 2021). Despite their potential, JSDMs have rarely been applied to pond systems, where metacommunity theory was first built (Leibold & Chase 2018; Leibold *et al*. 2022).

## Introduction

Understanding what governs the distribution and abundance of species among discrete habitat units, such as ponds, remains a central goal of community ecology. Metacommunity theory provides the framework for this question, positing that environmental filtering, dispersal limitation, and ecological drift act jointly on a regional species pool to generate the patterns of abundance and turnover that ecologists observe in the field (Thompson *et al*. 2020). For two decades, this framework has been operationalised mainly through variation partitioning on community matrices, which returns a single metacommunity-wide partition of environment against space and its interaction (reviewed in Leibold & Chase 2018). However, such a partition can conceal pronounced heterogeneity in how individual species and local communities contribute to assembly, and this internal structure is often where the ecologically interesting signal lies (Leibold *et al*. 2022).

Amphibians in pond networks offer an unusually clean test of species-level metacommunity assembly. Each pond is a discrete, well-bounded patch, ponds are arrayed at spatial scales that overlap the dispersal distances of many pond-breeding frog species, and the within-pond environment varies along gradients of depth, hydroperiod, canopy cover, vegetation, and predatory fish that are themselves spatially structured (Wellborn *et al*. 1996; Werner *et al*. 2007; Provete *et al*. 2014). Frogs are a good model group, as their biphasic life cycle couples adult breeding-site choice, which pre-structures the larval pool before any aquatic filter acts (Resetarits *et al*. 2005; Edelaar *et al*. 2008; Provete *et al*. 2014), to larval performance within the pond (Van Buskirk 2009). Among larval traits, body shape is the single most informative axis of variation, because it reflects swimming performance (Hoff & Wassersug 2000), microhabitat use along the neustonic-benthic continuum (Altig & McDiarmid 1999; Marques *et al*. 2019b), and predator-induced defences (Van Buskirk 2009). As a result, a pondscape scored for body shape offers, in one system, the environmental gradients, the connectivity structure, and the trait axis needed to test metacommunity assembly one species at a time.

Despite this promise, three gaps stand out. First, Amazonian *terra firme* pondscapes remain underrepresented, because the foundational work on their tadpole assemblages is confined to a handful of studies concerned with species richness, composition or breeding-site partitioning rather than with trait-environment matching (e.g., Gascon 1995; Almeida *et al*. 2015; Ganança *et al*. 2021). Moreover, although a previous study (Garey *et al*. 2023) reported a weaker niche-based signal in the Amazon than in other Brazilian biomes, it did not test which traits are filtered by which gradients within *terra firme*. Second, the analytical layers that the internal-structure programme requires have rarely been combined: the fourth-corner block and the residual latent variables are now estimable within a single model (Niku *et al*. 2021; Korhonen *et al*. 2025; Van Der Veen *et al*. 2023), yet tadpole studies have so far relied either on variation partitioning (e.g., Provete *et al*. 2014; Pelinson *et al*. 2022; Garey *et al*. 2023) or on the fourth-corner block alone (e.g., Dos Santos *et al*. 2025). Third, inferences about metacommunity assembly are known to be scale-contingent (Melchior *et al*. 2017; Viana & Chase 2019; Hajian-Forooshani & Chase 2026), yet broad conclusions are still routinely drawn from a single sampling extent. A densely sampled single locality, in which every pond of a coherent habitat is included, therefore offers a fine-scale complement to the biome-wide comparisons that dominate the tadpole literature.

Here, we analysed a 28-pond *terra firme* tadpole metacommunity in the Uatumã Biological Reserve, in the Central Amazon, with a fourth-corner generalised linear latent variable model that simultaneously estimates the trait-environment coupling, the residual biotic structure, and the contribution of pond-network connectivity. Using body and tail morphometrics to describe larval shape, we tested three predictions: (i) among the measured environmental gradients, pond depth will be the dominant environmental filter on body shape, acting most strongly on a tail-and-musculature dimension of shape, because depth covaries with water-column structure and predation risk across tropical pondscapes, which are known filters of tadpole body and tail shape (Queiroz *et al*. 2015; Dos Santos *et al*. 2025); (ii) the metacommunity hides pronounced community internal structure, such that some species will be environmentally driven, with distributions well explained by the environmental predictors, whereas others are not, which would imply biotic associations or unmeasured habitat that a single snapshot cannot resolve (Leibold *et al*. 2022); and (iii) once environment and traits are accounted for, there will be little residual spatial autocorrelation remaining, in keeping with the weak niche-based structuring reported for Amazonian tadpole metacommunities (Garey *et al*. 2023). By analysing a species-poor Amazonian pondscape one species at a time, we ask where a single metacommunity-wide answer would have masked the underlying mechanisms.

## Material and Methods

### Study site

Tadpole communities were sampled at Uatumã Biological Reserve (0° 50’ and 1°55’ S; 58°50’ and 60°10’ W), a 938,721-ha Biological Reserve in Central Amazonia, in the Uatumã/Jatapu river basin (Amazonas, Brazil). It is in the left margin of the Balbina hydroelectric dam, on a transitional area of the Central Amazonia and the Guyana Shield.

The reserve lies within the *Uatumã–Trombetas Moist Forests* ecoregion; vegetation is dominated by *terra firme* dense rainforest, with patches of *igapó*, *campina* and *campinarana* along seasonally flooded margins. Climate is Köppen-Geiger’s Am, tropical hot and humid, without a dry season, but with a less rainy period from June to October, when monthly rainfall decreases, but rarely ceases. Mean annual rainfall ranges from 1,700 to 3,000 mm. The rainy season occurs from November to May (monthly mean 288 mm). Mean annual temperature is 26 °C, varying from 22.5 to 32°C (INMET 2016). Data from the rain gauge at the Balbina hydroelectric dam indicate a mean monthly rainfall of 305 mm from November to May, and a total of 2,800 mm between June 2024 and June 2025 (station 00159000, Balbina P-8; ANA 2026). Anuran reproduction in *terra firme* ponds tracks the wettest season, when temporary water bodies form on the forest floor and are colonised by larvae of leaf-litter and arboreal frog species (Pegorini 2013).

All samples in this study come from lentic water bodies (temporary forest pools, hereafter *ponds*) within the *terra firme* matrix of the Uatumã reserve. We did not include flooded-lake or stream sites, which differ strongly from forest pools in hydrology and tadpole assemblage composition.

### Sampling design

We used the field protocol developed for the SISBiota Brazilian-Tadpoles project and described in detail by Garey *et al*. (2023). For each water body, the field team recorded environmental descriptors covering pond morphometry (length, width, depth), bank shape (cliff/flat/inclined/excavated), bottom substrate (rock, gravel, sand, clay, mud, litter), aquatic and marginal vegetation composition (none, submerged, floating, erect herbaceous, shrubby, arboreal, *Typha*), canopy cover, predator fish presence, water colour, surrounding land use (long-cycle crops, short-cycle crops, capoeira, continuous forest, pasture), and Euclidean distance to the nearest permanent water body. Categorical compositional variables were recorded as ordinal cover classes (0, 1–20, 21–40, 41–60, 61–80, 81–100 %) and stored as the midpoint of each class.

Tadpoles were sampled with standardised dip-net effort and identified to species level under stereomicroscope. Voucher specimens are deposited in the Coleção Zoológica Professor Paulo Bührnheim, Universidade Federal do Amazonas (CZPB-UFAM 280–284, 382–541, 552–553). Linear morphometry was measured on a subsample of up to six individuals per species per pond, yielding 20 linear measurements. We retained only the species-mean values of seven body-and-tail traits known to capture the dominant body-shape axes in tadpoles (Altig & McDiarmid 1999; Strauß *et al*. 2010; Queiroz *et al*. 2015), four body dimensions relevant to habitat and microhabitat use (total length-TL, body length-BL, body width-BW, and body height-BH), and three tail morphology relevant to locomotion and microhabitat use (height of the caudal musculature-HCM, height of the ventral fin-HVF, and width of the caudal musculature-WCM).

Of all ponds, 33 had complete environmental, abundance, and morphometric data, but tadpoles of the analysed species occurred in only 28 of them. Six species measured in other habitats or localities had no records in these ponds and were excluded. We also excluded one singleton: *Osteocephalus taurinus*, because its species-specific parameters cannot be estimated; the model including it is reported in Table S2. One species (*Chiasmocleis hudsoni*) had incomplete morphometric data and is not represented in the abundance matrix, thus it was excluded. The final analytical dataset comprised 28 ponds × 11 species × 7 body-shape traits. All 33 ponds were kept in the pond network (see below), because unoccupied ponds may still act as stepping stones for adult dispersal.

### Data analysis

We followed Davis & Kay (2023) and Zuur & Ieno (2016) for describing data analysis. All analyses were carried out in R 4.6.1 (R Core Team 2026). The analytical pipeline and main outputs are summarised in Fig. S1. We assessed sampling sufficiency using rarefaction–extrapolation and sample coverage curves implemented in the iNEXT package (Hsieh *et al*. 2016). We inspected each predictor for (i) outliers, (ii) non-normal distribution, (iii) zero inflation, (iv) collinearity and (v) interactions, following the data-exploration protocol of Zuur *et al*. (2010). The six continuous predictors (pond depth, canopy cover, distance to the nearest permanent water body, the two vegetation PCs described below, and closeness centrality) were weakly correlated (|r| ≤ 0.49, between in-water vegetation and closeness centrality; |r| = 0.53 between canopy cover and predator fish presence), and multicollinearity was negligible (VIF ≤ 1.47).

Marginal (five categories) and in-water vegetation (five categories) were each summarised by a Principal Component Analysis (PCA) on the centred log-ratio (CLR) transformation of the composition matrix (Aitchison 1986), computed for the 33 sampled ponds. Zero values were replaced by half the column minimum using non-parametric multiplicative simple imputation (Martín-Fernández *et al*. 2003) before the CLR, and categories that were absent or nearly absent at Uatumã were dropped. We retained the first component of each PCA to describe pond vegetation heterogeneity. Because these axes (Table S3) entered the model only as summary covariates, a single component per composition kept the number of predictors low relative to the number of ponds. The first axis of marginal vegetation (PC1vegM, 38.7% of the variance) contrasts margins dominated by creeping and erect herbs with margins carrying cattail (*Typha* spp.) and shrubs, so higher scores indicate taller emergent and woody marginal vegetation. The first axis of in-water vegetation (PC1vegI, 58.1% of the variance) contrasts open water with a water column carrying submerged, herbaceous, woody, or cattail vegetation, so higher scores indicate ponds with little or no in-water vegetation.

### Body-shape morphospace

Body-shape variation was summarised by log-shape ratios (Mosimann 1970): for each species, we divided each of the seven mean trait values by the geometric mean of the seven traits of that species, then took the natural logarithm. The resulting size-corrected matrix was decomposed by PCA. The broken-stick criterion (Peres-Neto *et al*. 2005) retained only the first PC (65.3% of the variance; Fig. S6). We nonetheless retained the first two PCs (together 82.0%) a priori, so that a second, independent shape axis could be tested in the trait-environment model. Significance of trait loadings on each PC was assessed by bootstrap confidence intervals, following Peres-Neto *et al*. (2003). We resampled the 11 species with replacement (R = 1,000 replicates), recomputed the log-shape ratios and the PCA in each replicate, matched the orientation of each bootstrapped axis to the observed one, and report each loading with its 95 % bootstrap CI. A loading was considered significant if its 95 % CI excluded zero.

### Pond-network centrality

Landscape connectivity can shape which species reach each pond, so we summarised each pond’s position within the wider pondscape with a single connectivity index, following Estrada & Bodin (2008), Illarze *et al*. (2024), and Fournier *et al*. (2017). We represented the 33 ponds as a network in which two ponds were linked whenever the geographic distance between them was shorter than a threshold *d.* Then, we described the position of each pond in that network through its closeness centrality, a measure that is high when a pond can be reached from every other pond through short paths and low when it lies on the periphery of the pondscape. Because the linkage distance most relevant to dispersing larvae is not known beforehand, we varied *d* from 0.5 to 10 km in steps of 0.5 km and, at each step, recomputed the closeness centrality of every pond with the R package igraph (Csárdi & Nepusz 2006). We then retained the threshold at which centrality was most strongly correlated with local species richness (*d* = 4 km, Pearson *r* = 0.26), taking this to be the scale at which connectivity best tracks the observed distribution of larvae. Because the 33 ponds span only a few kilometres and several ponds share the same GPS fix, the network is nearly complete at this threshold and the correlation varied irregularly across thresholds (Fig. S3), so closeness centrality should be interpreted as a coarse index of pond isolation (Fig. 1; Fig. S3; Fig. S4–S5).

**Figure 1.**
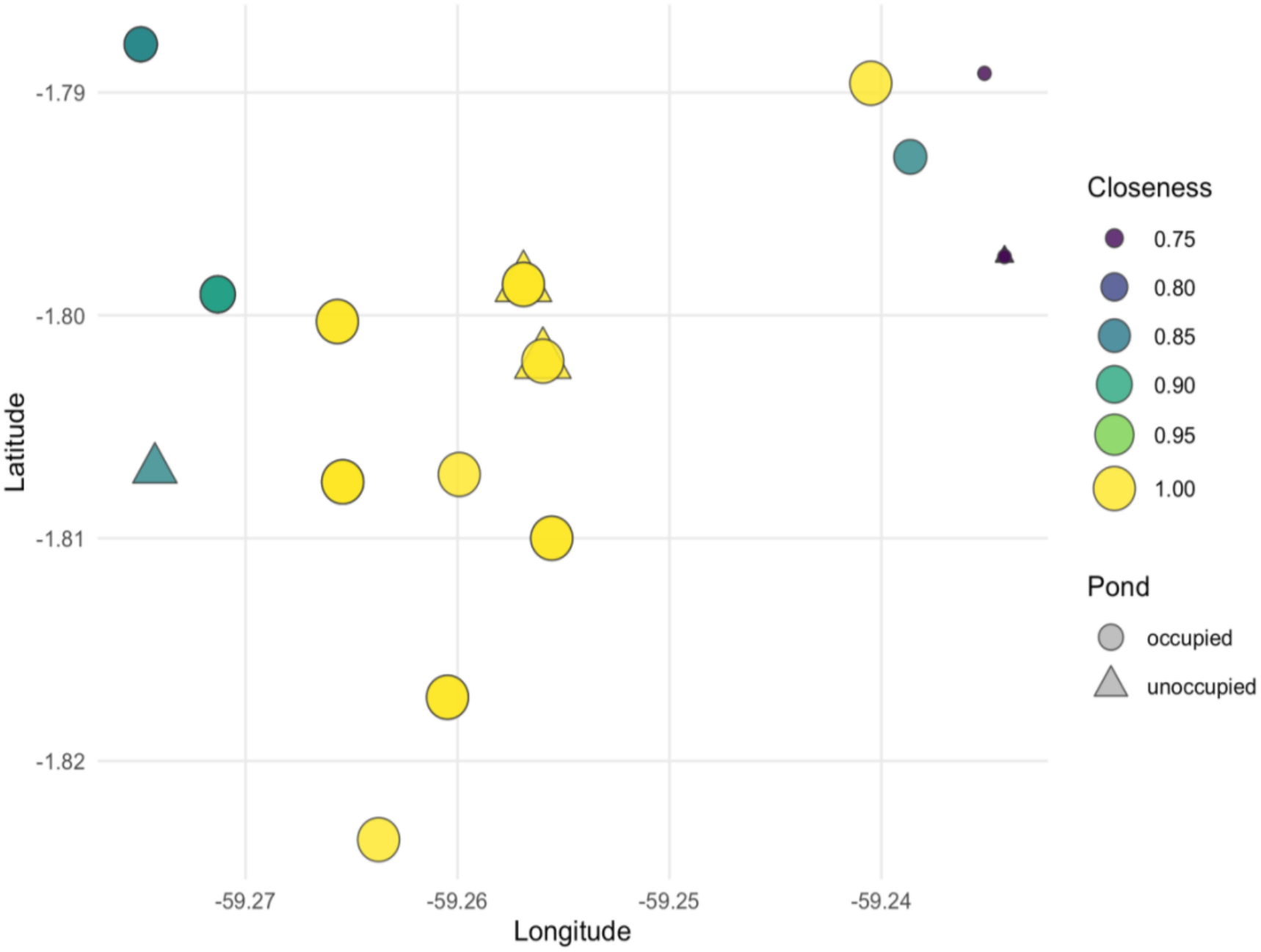
Spatial distribution of the 33 *terra firme* ponds sampled at the Uatumã Biological Reserve, central Amazon, Brazil. Symbol size and colour both show the closeness centrality of each pond in the network built with a 4-km linkage distance. Circles mark the 28 ponds where tadpoles of the analysed species were recorded, and triangles the five ponds without records. Several ponds share the same GPS fix and therefore overlap.

### Functional dispersion against a null model

We tested for non-random functional structure at two complementary scales: (i) per-pond trait spacing, using nearest-neighbour distance metrics and null models implemented in the comdynamite R package (Provete 2026) on species-mean trait data, and (ii) the metacommunity as a whole, using a kernel-density-based functional space null model from the funspace R package (Carmona *et al*. 2024) on the same body-shape morphospace.

The per-pond multi-trait dispersion in body-shape space was quantified using the mean nearest-neighbour distance (MNND) computed on the two retained body-shape PCs. The MNND computes the average morphological distance between each species and its closest neighbour in multidimensional trait space (Ricklefs & Travis 1980), thereby quantifying how tightly species are packed within a community’s niche space. Only 19 of the 28 occupied ponds (68%) contained ≥ 2 species for which complete morphometric data were available for the seven traits, the minimum requirement for computing MNND. We also computed the coefficient of variation of the nearest-neighbour distances (CVNND) for ponds with at least three species, which measures how regularly species are spaced in shape space. The null distribution of both metrics was generated with the regional.pop.prab null model (Taudière & Violle 2016): the trait values of all species occurrences across ponds were permuted among occurrences, and the metrics were recomputed in each of 999 randomisations. This null model keeps the richness of each pond and the occupancy frequency of each species in the region but breaks the link between species identity and pond. Standardised effect sizes (SES) were computed as SES = (observed − mean of the null)/standard deviation of the null, with |SES| > 1.96 interpreted as non-random clustering (negative) or overdispersion (positive).

At the metacommunity scale, where the species pool is large enough to support a two-dimensional trait-density estimate, we tested whether the metacommunity morphospace occupies more or less functional volume than a parametric null, using the multivariate-normal null model of Carmona *et al*. (2021). The metacommunity functional space (Fig. S8B) was built from the same species-mean PC scores; the null distribution was generated as 999 multivariate-normal draws with the same mean and covariance as the observed coordinates.

### Joint species-distribution model

Linking species distributions to their functional traits formalises the fourth-corner problem (Legendre *et al*. 1997) of how trait values shift the way species respond to environmental gradients (Peres-Neto *et al*. 2017). In its latent-variable form, a fourth-corner JSDM decomposes the response of each species to a gradient into a slope shared by all species and a trait-modulated deviation that measures the trait-environment interaction (Niku *et al*. 2021; but see ter Braak 2026). Residual species covariance, captured by the latent variables, then represents the co-distribution that neither the measured environment nor the traits explain (Pichler & Hartig 2020).

The pond-by-species abundance matrix (28 ponds, 11 species) was modelled with a Generalised Linear Latent Variable Model (GLLVM; Niku *et al*. 2019; Korhonen *et al*. 2025), as implemented in the gllvm R package. We used a negative binomial distribution with a log link, species-specific intercepts, and species-specific dispersion parameters, which accommodates the overdispersion typical of tadpole counts. Latent variables (LV) capture missing predictors and resemble ordination axes, with their number controlling model complexity (Warton *et al*. 2015). We used one LV, which minimised AICc (Burnham & Anderson 2002) among fits of the model described below with zero to two LVs. The latent variable was left spatially unstructured. A Mantel correlogram of residual dissimilarity against geodesic distance showed no spatial autocorrelation at any distance class (Fig. S10), so the residual structure did not require an explicit spatial term.

The fourth-corner model included: (i) the main effects of the six continuous predictors and predatory fish presence on species abundance; (ii) the trait-by-environment interactions, formed by crossing each of the six continuous predictors with each of the two body-shape axes; and (iii) one unstructured residual latent variable. Estimation used the extended variational approximation, with ten random starts. The model converged, the covariance matrix of the estimates was positive definite, and estimates and standard errors were stable across random seeds. Each interaction was tested with a Wald 95% CI and interpreted as supported when the interval excluded zero. The global significance of the trait-environment interactions was tested with a likelihood-ratio test against a reduced model that kept the main effects and the latent variable but dropped the interactions.

We then decomposed, for each species, the variance of the linear predictor into the contribution of each model term (variance partitioning), following Leibold *et al*. (2022). To summarise the fourth-corner coefficients in a single figure, we built a quadriplot from the same model. Because gllvm standardises traits and continuous predictors before fitting, we placed species at their standardised scores on the two body-shape axes, drew each continuous predictor as an arrow given by its two interaction coefficients, and placed each pond at the product of its standardised predictor values and the interaction matrix. In this plot, the inner product between a predictor arrow and a species point equals the trait-mediated slope of that species on that predictor, and the inner product between a pond and a species equals the contribution of the trait–environment interactions to the expected log abundance of that species in that pond. Since the model has only two traits, the plot represents the interaction matrix exactly. We added the correlations of the log shape ratios with the two body-shape axes as a fourth layer to help interpret the axes.

### Per-species response curves

We visualised the predicted abundance of each species along the four predictors with supported interactions (depth, closeness centrality, marginal vegetation, and canopy cover), varying each predictor across ±2 standard deviations, while holding the others at their mean and predator fish presence at its reference level. For each species, we combined its intercept, the common slope, and its trait-modulated deviation, and back-transformed the result to the abundance scale through the log link.

### Model validation and reporting

We assessed model adequacy with 1,000 datasets simulated from the fitted model conditional on the predicted latent variable. We compared the observed and simulated dispersion and number of zeros, tested whether the simulation-based quantile residuals followed a uniform distribution (Kolmogorov–Smirnov test), and inspected the Dunn–Smyth residuals against the linear predictor and in a normal quantile plot (Fig. S12). We also inspected the Mantel correlogram of residual dissimilarity against geodesic distance (Fig. S10) and the residual species-by-species correlation matrix, which we displayed as a network of the species pairs with |r| ≥ 0.5 (Fig. 4). Because no species pair had 0.40 < |r| < 0.62, this threshold does not separate pairs with similar correlations. To check whether excluding the singleton changed our conclusions, we refitted the same model with all 12 species (Table S2). All data and R code used to run analysis are available in Zenodo (Provete *et al*. 2026).

## Results

Local species richness was low (median = 2, max = 6). However, sample-coverage and rarefaction–extrapolation curves indicated near-asymptotic coverage in most ponds with ≥ 2 detected species (Fig. S2).

Four trait–axis associations were supported (Table S1, Fig. S7). The height of the ventral fin (HVF) loaded positively on PC1 (0.81), whereas the height (HCM, −0.36) and width (WCM, −0.32) of the caudal musculature and total length (TL, −0.30) loaded negatively. Thus, PC1 contrasts species with tall ventral fins and relatively low, narrow caudal musculature, such as *Phyllomedusa bicolor* and *Boana geographica*, with species with low ventral fins and a more robust tail, such as *Dendropsophus* cf. *nanus* and *Ameerega hahneli*. No loading on PC2 had a 95% CI that excluded zero; its largest loading was body width (BW, 0.83), opposed to the width of the caudal musculature (WCM, −0.32) and body height (BH, −0.31), so PC2 roughly separates wide-bodied from narrow-bodied species. The functional space (Fig. S8) shows the 11 species spread across PC1 × PC2 without forming any clear cluster.

The MNND-SES values were within the ±1.96 boundary for 17 of the 19 ponds (range −1.09 to 2.39, mean 0.59; Fig. S9). The two exceptions, AMMU14 (SES = 2.39) and AMMU65 (SES = 2.37), were functionally overdispersed, and no pond showed significant clustering. The CVNND-SES of the eight ponds with at least three species ranged from −1.88 to −0.63. All values were negative, indicating a weak tendency towards regular spacing of species in shape space, but none crossed the −1.96 boundary. The shape space of most ponds was therefore randomly organised relative to the regional species pool (Fig. S8B). At the metacommunity scale, the observed functional richness (FRich = 0.782) was close to the null mean (0.763), giving a standardised effect size of 0.15 and a non-significant two-sided *P* = 0.862 (Fig. S8). The metacommunity therefore occupies a volume of trait space indistinguishable from random.

The fourth-corner model fitted the data adequately. The observed dispersion and number of zeros did not differ from those simulated from the model (*P* = 0.61 and *P* = 0.69, respectively), the simulation-based quantile residuals did not depart from uniformity (Kolmogorov–Smirnov *P* = 0.77), and the Dunn–Smyth residuals showed no trend with the linear predictor (Fig. S12). Per-species variance partitioning revealed strong heterogeneity among species in what drives their distribution (Fig. 2). Averaged over species, the residual latent variable accounted for about half of the explained variance (49.4%), followed by pond depth (18.6%), closeness centrality (11.9%), canopy cover (9.0%), marginal vegetation (PC1vegM, 7.4%), in-water vegetation (PC1vegI, 2.8%), distance to the nearest permanent water body (0.9%), and predator fish presence (< 0.1%). However, these means conceal clear contrasts among species. For example, *Boana geographica* (0%), *Phyllomedusa bicolor* (2%), and *Boana fasciata* (3%) had almost no latent-variable contribution, and their explained variance was dominated by depth (42–51%), closeness centrality (15–34%), and canopy cover (11–32%); these are environmentally driven species. At the opposite end, five species, *Rhinella proboscidea* (91%), *Amazophrynella minuta* (79%), *Dendropsophus* cf. *nanus* (76%), *Allobates* sp. (74%), and *Osteocephalus* sp. (71%) had most of their explained variance attributed to the latent variable; these are associations-driven species, whose distribution is poorly predicted by the measured predictors. The remaining three species were intermediate (39–58%), and in two of them, *Allobates femoralis* and *Ameerega hahneli*, marginal vegetation accounted for more than a quarter of the explained variance.

**Figure 2.**
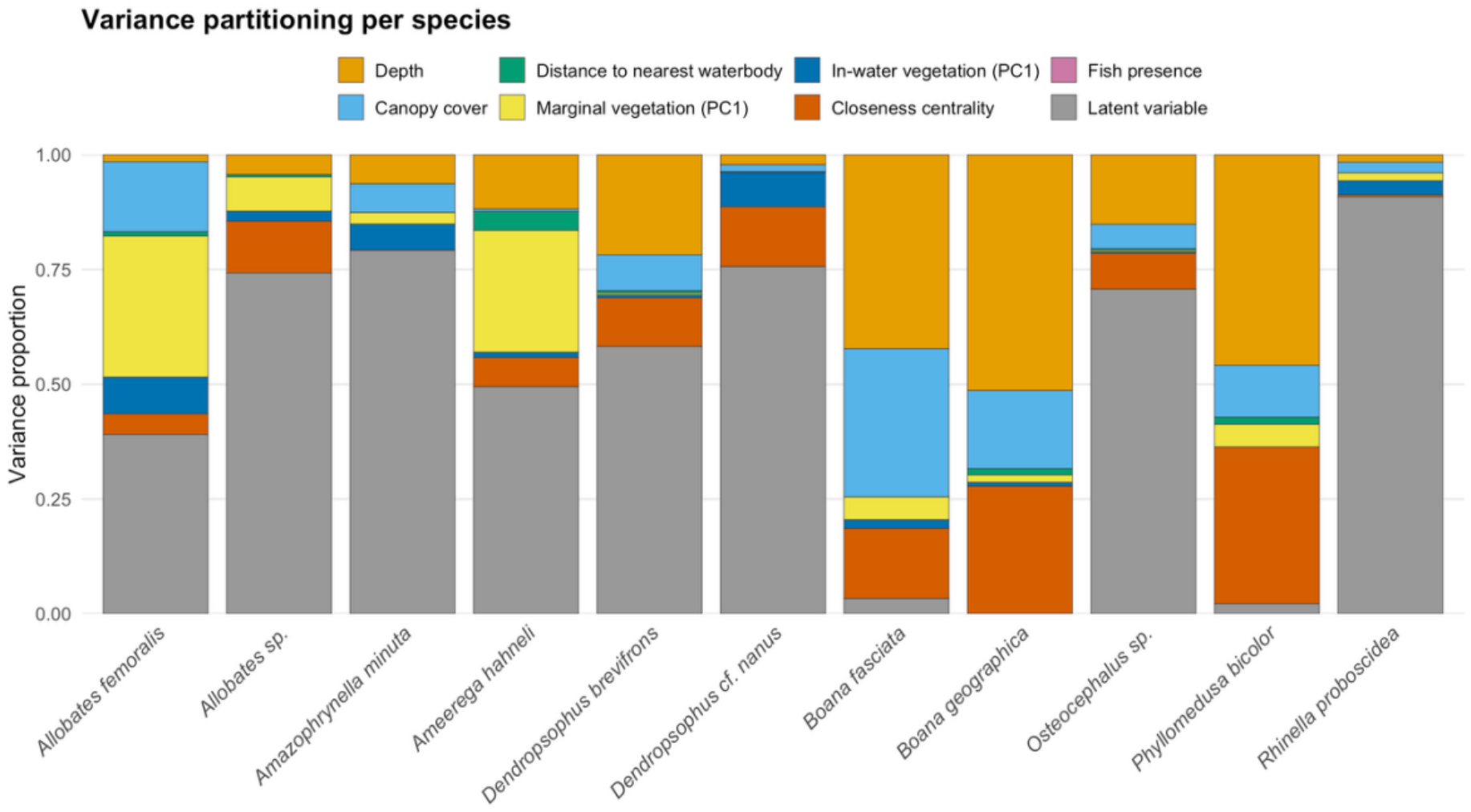
Per-species variance partitioning of the fourth-corner model. Each bar shows the fraction of the variance of the linear predictor of one species attributable to each predictor and to the residual latent variable. Notice the contrast between species dominated by the latent variable (e.g., *Rhinella proboscidea*) and species mostly explained by depth, closeness centrality, and canopy cover (the two *Boana* species and *Phyllomedusa bicolor*). Marginal and in-water vegetation are the first axes of the CLR-PCAs of marginal (PC1vegM) and in-water (PC1vegI) vegetation cover.

Predicted abundance increased with depth and canopy cover in all species, because the common slopes of both predictors were positive (depth β = 1.19, 95% CI [0.63, 1.75]; canopy cover β = 0.92 [0.31, 1.53]). The trait-environment interactions changed the steepness of these responses (Fig. S11). The response to depth was steepest in *Phyllomedusa bicolor*, *Boana geographica*, *Dendropsophus brevifrons*, and *Osteocephalus* sp., and shallowest in *Allobates* sp., *Ameerega hahneli*, and *Dendropsophus* cf. *nanus*. Species were ranked similarly along closeness centrality, whose common slope included zero, and along marginal vegetation, where taller emergent and woody margins reduced the predicted abundance of most species, but not of *P. bicolor*.

The trait-environment interactions (Fig. 3) were jointly significant (likelihood-ratio test, *D* = 43.00, *df* = 12, *P* < 0.001), and seven of the 12 interactions had a 95% Wald CI that excluded zero. Body-shape PC1 interacted positively with depth (β = 1.39, 95% CI [0.89, 1.90]), closeness centrality (β = 1.05 [0.26, 1.84]), canopy cover (β = 0.63 [0.15, 1.11]), and marginal vegetation (β = 0.54 [0.11, 0.97]). This means that species with tall ventral fins and relatively low, narrow caudal musculature, such as *Phyllomedusa bicolor*, *Boana geographica*, *Dendropsophus brevifrons*, and *Osteocephalus* sp. responded more positively to all four predictors. Body-shape PC2 interacted negatively with closeness centrality (β = −1.14 [−2.00, −0.28]), depth (β = −0.76 [−1.48, −0.05]), and marginal vegetation (β = −0.64 [−1.26, −0.02]), so narrow-bodied species also responded more positively to these predictors. Interactions with distance to the nearest permanent water body and in-water vegetation were not supported. Including *Osteocephalus taurinus* did not change any of these conclusions (Table S2).

**Figure 3.**
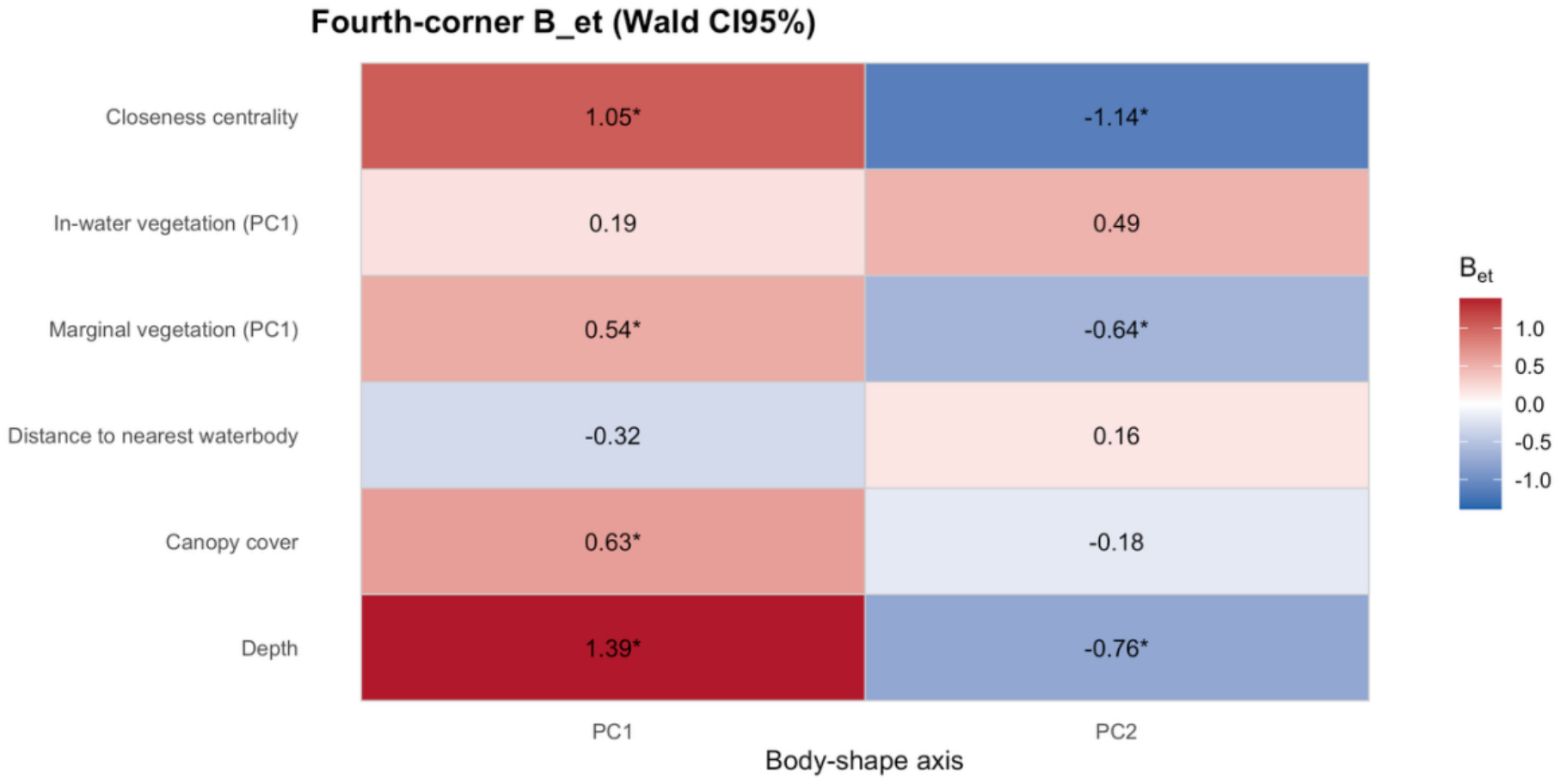
Fourth-corner trait-environment interaction coefficients. Body-shape PC1 increases with the height of the ventral fin and decreases with the height and width of the caudal musculature and with total length; PC2 increases with body width (no loading significant). Values in cells are standardised coefficients, and an asterisk marks a 95% Wald confidence interval that excludes zero. Notice that depth, closeness centrality, and marginal vegetation interact with both shape axes, in opposite directions.

**Figure 4.**
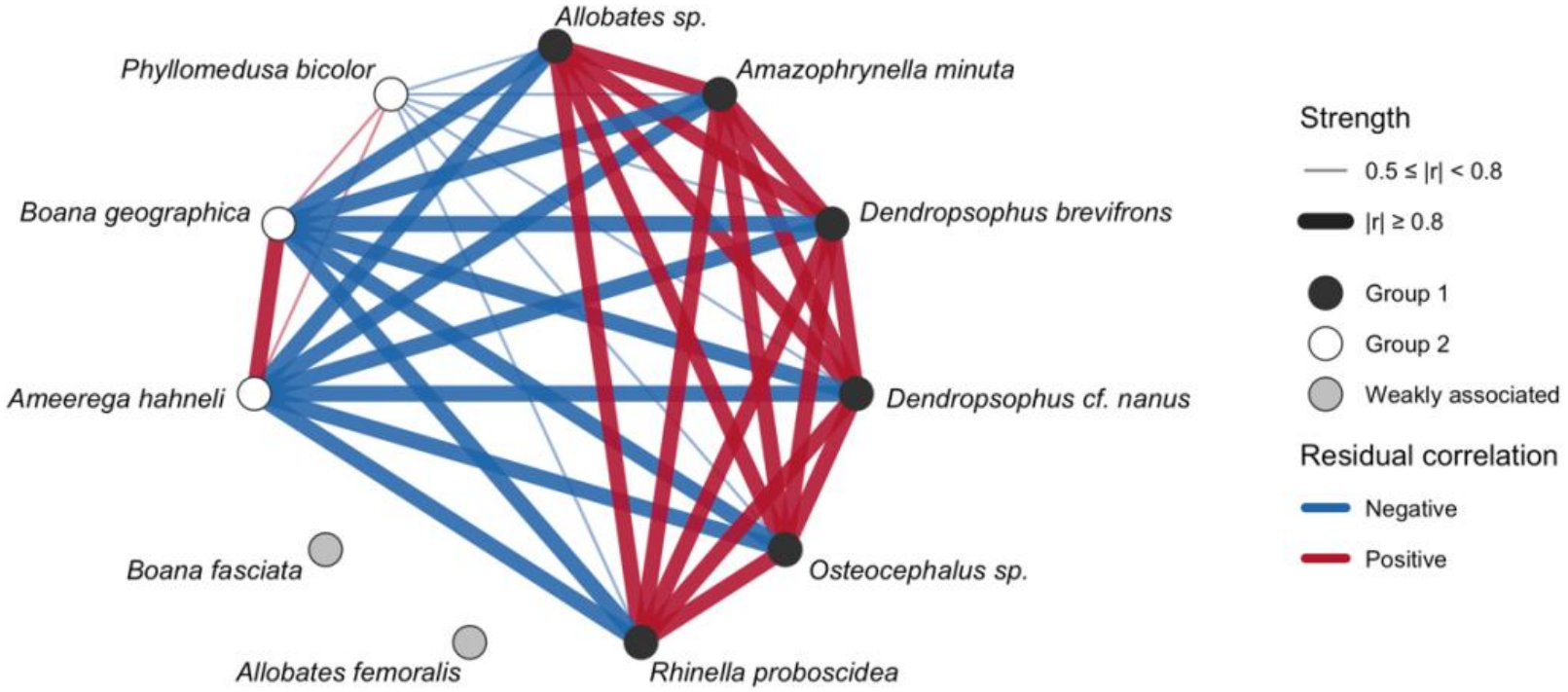
Residual correlation network of the fourth-corner model, derived from its single latent variable. Nodes are species, and edges link the pairs with |r| ≥ 0.5; red edges are positive and blue edges negative correlations, and thin and thick edges mark 0.5 ≤ |r| < 0.8 and |r| ≥ 0.8, respectively. Both thresholds fall in empty intervals of the |r| distribution (no pair had 0.40 < |r| < 0.62 or 0.66 < |r| < 0.90). Black and white nodes mark the two groups of species with opposite responses to the latent variable, and grey nodes mark the species with no correlation above the threshold; the full matrix is shown in Fig. S13. Notice that *Ameerega hahneli*, *Boana geographica*, and *Phyllomedusa bicolor* are positively correlated with one another and negatively correlated with every species of the other group, whereas *Allobates femoralis* and *Boana fasciata* are only weakly correlated with the other species.

After accounting for the fixed effects, the residual species-by-species correlation matrix (Figs 4 and S13) showed two groups of species. *Rhinella proboscidea*, *Amazophrynella minuta*, *Dendropsophus brevifrons*, *D.* cf. *nanus*, *Allobates* sp., and *Osteocephalus* sp. were strongly and positively correlated with one another (*r* > 0.9), whereas *Ameerega hahneli*, *Boana geographica*, and *Phyllomedusa bicolor* were negatively correlated with this group. *Allobates femoralis* (|*r*| ≈ 0.4) and *Boana fasciata* (|*r*| ≤ 0.21) were only weakly correlated with the other species. Because the model has a single latent variable, these correlations are the product of the species loadings on that axis, so they describe how species share one unmeasured gradient rather than independent pairwise associations.

The fourth-corner quadriplot (Fig. 5) summarises these interactions. The arrows of depth, closeness centrality, marginal vegetation, and canopy cover point towards the region of shape space occupied by species with tall ventral fins and low, narrow caudal musculature, where *P. bicolor*, *B. geographica*, *D. brevifrons*, and *Osteocephalus* sp. lie, and away from *Allobates* sp. and *A. hahneli*. Ponds were spread mostly along the same direction, so that the few ponds with high values of these predictors lie near the tips of their arrows and are where the interactions predict the highest relative abundance of tall-finned species. The arrows of in-water vegetation and distance to the nearest water body pointed instead towards *R. proboscidea* and *A. minuta* and towards *A. femoralis*, respectively, but none of their interactions was supported.

**Figure 5.**
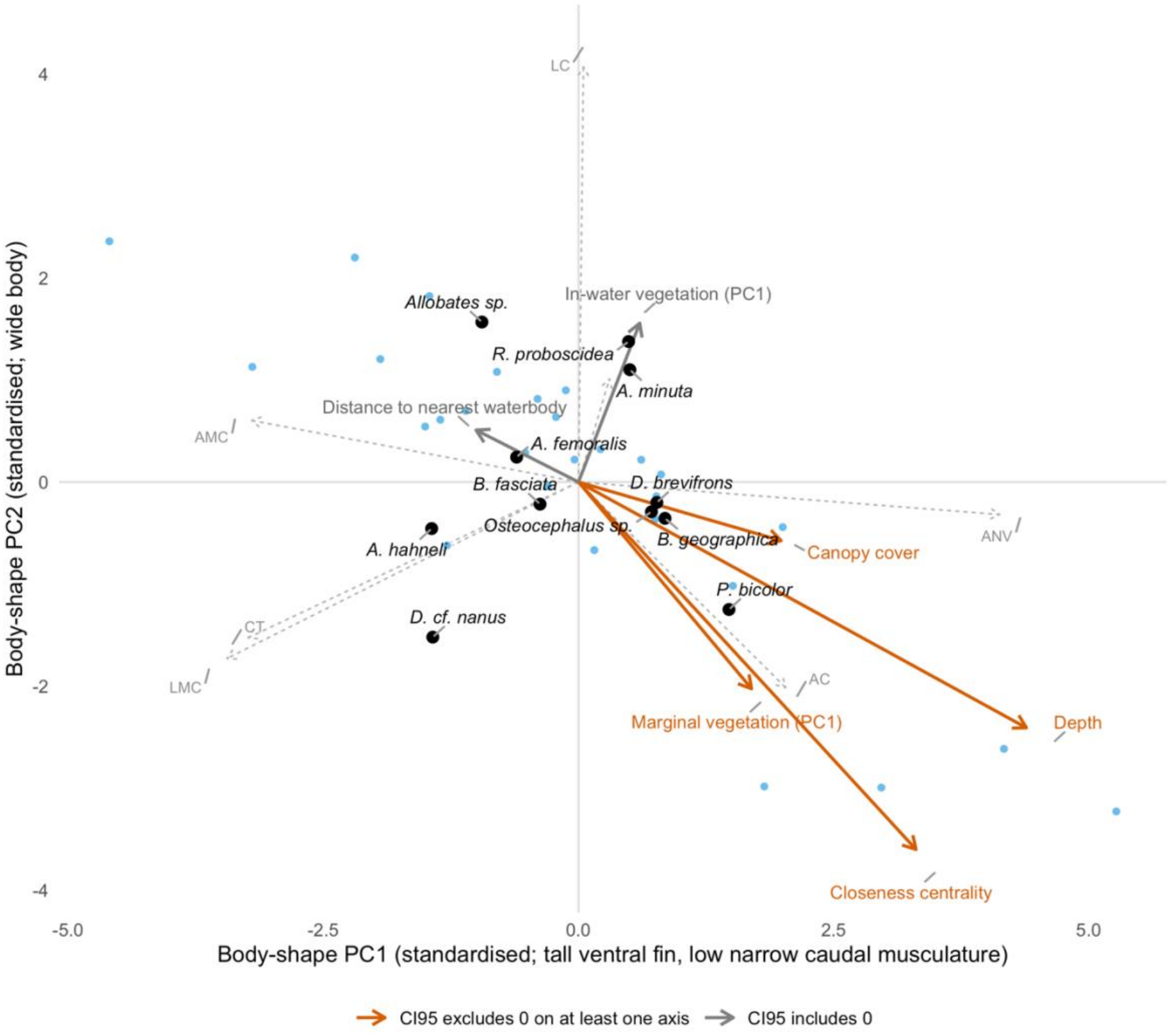
Quadriplot of the fourth-corner model. Black points are species at their standardised scores on the two body-shape axes; arrows are the interaction coefficients of each continuous predictor with PC1 and PC2, with orange arrows marking predictors with at least one interaction whose 95% Wald confidence interval excludes zero; blue points are ponds, placed at the product of their standardised predictor values and the interaction matrix; dashed grey arrows are the correlations of the log shape ratios with the two axes (shown only for |r| > 0.5, on a separate scale). The inner product of an arrow and a species point is the trait-mediated slope of that species on that predictor, and the inner product of a pond and a species point is the interaction contribution to the expected log abundance of that species in that pond. Species names are abbreviated to genus initial and epithet. It is important to note that the quadriplot shows only the trait-mediated part of the response; the main effects, the species-specific intercepts, and the latent variable, which accounted for about half of the explained variance, are not represented.

## Discussion

Body-shape variation among tadpoles across this Central Amazon pondscape was structured by a single shape axis filtered by several pond features, set against a heterogeneous species-level background. Seven of the 12 trait-environment interactions we tested were supported, and most of them involved the same contrast: deeper, more central, and more shaded ponds, and ponds with taller emergent marginal vegetation, favoured species with tall ventral fins and relatively low, narrow caudal musculature. The per-species variance partition was, by contrast, far from uniform. Three species were well predicted by the measured predictors, five were driven mostly by the residual latent variable, indicating co-distribution that the measured environment and traits do not explain, and the remaining three responded to both. Two negative results accompanied this pattern: model residuals showed no spatial autocorrelation, and only two ponds departed from the trait-spacing expectation of the null model, both towards overdispersion. Together, these results point to a layered metacommunity assembly process in which local habitat filters acting on one shape axis, species-specific reliance on measured *vs.* unmeasured drivers, and temporal dynamics, which our single snapshot cannot resolve, act together rather than as competing alternatives.

The interaction between depth and body-shape PC1 indicates that species with tall ventral fins and relatively low, narrow caudal musculature reach higher abundances in deeper ponds. This agrees with previous evidence. Depth has repeatedly emerged as the strongest environmental driver of tadpole community structure across several Neotropical ecoregions. Queiroz *et al*. (2015) described a unimodal relationship between pond depth and functional tadpole diversity in agricultural ponds. Similarly, tadpole traits were most strongly associated with water depth, pH, and vegetation in ponds and streams of the southern Atlantic Forest (Dos Santos *et al*. 2025), and water depth positively influenced every dimension of tadpole diversity in subtropical temporary ponds of the Pampa (Dalmolin *et al*. 2022). Because these three studies come from the Atlantic Forest and the Pampa, our results extend the depth filter to terra firme Amazonia. Permanent ponds tend to be deeper and to harbour more predators than temporary ones (Wellborn *et al*. 1996). We sampled only temporary ponds, so the depth gradient was short, yet it was sufficient to act as a filter on species composition and on traits related to microhabitat use and predator escape. The same depth-related morphological filter seems sensitive even to mild land-use change in Atlantic Forest coastal pondscapes (Boelter *et al*. 2024). Herein, the species favoured in deeper ponds include tadpoles that occupy the middle of the water column, such as *Phyllomedusa bicolor* and *Boana geographica* (Schiesari *et al*. 2022; Rossa-Feres 2024). Moreover, both species are unpalatable to several fish species (Schiesari *et al*. 2022). Therefore, water-column depth seems to operate as a generic niche axis on tadpole body shape, and our results show that this filter is detectable even in the numerically sparse assemblages of *terra firme* Amazonia.

The same shape axis also mediated the responses to canopy cover, marginal vegetation, and pond connectivity. Species with tall ventral fins and narrow caudal musculature were favoured in more shaded ponds and in ponds whose margins carry taller emergent and woody vegetation, which suggests that these structural features act together with depth as components of a single habitat-structure gradient. Tall fins and a slender caudal musculature are typical of tadpoles that occupy the water column (Altig & McDiarmid 1999), so deeper, shaded, and vegetated ponds seem to offer the microhabitat and refuge these species need. The interaction with closeness centrality was unexpected. Central ponds favoured the same species, which may indicate that adults of these species, mostly arboreal hylids and phyllomedusids, preferentially breed in ponds that are well connected to others, or that central ponds are also structurally more complex. However, closeness centrality was a coarse index in our nearly complete pond network, and *Phyllomedusa bicolor*, one of the species that drove this interaction, occurred in a single pond. As a result, we interpret the connectivity interaction with caution, as a hypothesis on adult breeding-site choice to be tested with more ponds and multi-year sampling.

Our main result is the heterogeneity of structuring factors hidden in the metacommunity. On average, the residual latent variable accounted for about half of the explained variance (49.4%), followed by depth (18.6%) and closeness centrality (11.9%), but these means average over species with very different responses. Five species (*Rhinella proboscidea*, *Amazophrynella minuta*, *Dendropsophus* cf. *nanus*, *Allobates* sp., and *Osteocephalus* sp.) had more than 70% of their explained variance attributed to the latent variable, so their distributions were largely unrelated to the measured predictors. At the opposite extreme, the two *Boana* species and *Phyllomedusa bicolor* had almost no latent-variable contribution and were well predicted by depth, closeness centrality, and canopy cover. Interestingly, two of these environmentally driven species, *B. geographica* and *P. bicolor*, lie at the high end of body-shape PC1, which suggests that the habitat filter acts most strongly on species with this morphology. This is precisely the internal structure that Leibold *et al*. (2022) proposed to examine, instead of summarising a metacommunity by one global partition among environmental, spatial, and biotic factors. A latent-variable-driven species is not necessarily one without environmental requirements, because its distribution may track habitat features we did not measure or within-species trait variation that species means cannot capture. Indeed, tadpoles fine-tune their morphology to local pond conditions (Marques *et al*. 2018, 2019a), and Pujol-Buxó *et al*. (2017) found that intraspecific morphological variation along the pond-permanence gradient runs in the predicted direction, yet is often modest under natural conditions. When ponds that differ in depth and canopy cover are interspersed at the kilometre scale, spatially heterogeneous selection seems to favour plastic responses within species over fixed differences among species (Van Buskirk 2017). Accordingly, intraspecific trait variation accounts for about a third of total trait variability in Atlantic Forest tadpole metacommunities (Jordani *et al*. 2019; Dalmolin *et al*. 2020), consistent with the longstanding view of tadpoles as highly plastic organisms (Altig 2006; Van Buskirk 2009). We therefore interpret the residual latent variable not as noise, but as a species-specific axis that likely absorbs unmeasured habitat structure and within-species variation that our species-mean traits cannot capture.

Contrary to the conclusion of the previous biome-scale study that niche-based processes structure Brazilian tadpole metacommunities in every biome except the Amazon (Garey *et al*. 2023), we detected trait–environment filtering within a single Amazonian locality. This filtering acted on species abundances along one shape axis, whereas morphological dispersion within ponds was random in all but two ponds. Niche-based structure here therefore seems to operate through which species reach high abundances in which ponds, rather than through trait spacing among co-occurring species. It is widely known that the balance between deterministic and stochastic structure shifts with the spatial extent sampled (Viana & Chase 2019; Melchior *et al*. 2017; Pelinson *et al*. 2022; Fava *et al*. 2023), so our single-extent snapshot marks one point on that continuum rather than a general claim about Amazonian metacommunities. Moreover, the measured environmental predictors together (38.7% of the explained variance, on average) outweighed pond connectivity (11.9%), which reproduces the qualitative pattern reported for another Central Amazon tadpole assemblage (Almeida *et al*. 2015). The strength of the trait–environment coupling we found contrasts with a recent synthesis of 80 datasets across ecosystems and scales, which found that traits explained metacommunity structure in only about a quarter of datasets under a multitrait approach (Jeliazkov & Chase 2024). One reason may be that tadpole body shape is directly linked to microhabitat use in the water column (Altig & McDiarmid 1999), so pond structure seems to filter this trait more tightly than the broad traits usually available for other taxa. Taken together, these results place the studied metacommunity closer to the niche end of the niche–neutral continuum (Gravel *et al*. 2006; Leibold & McPeek 2006) than expected for Amazonian assemblages, a scale- and pool-dependent shift that McPeek (2017) treats as an evolutionary as much as an ecological outcome. However, we stress that the sizeable residual latent-variable fraction shows that a large part of the co-distribution of species remains unexplained by the measured environment and traits.

In JSDMs, residual correlations are often interpreted as candidate biotic associations, positive entries pointing to facilitation or shared unmeasured microhabitat and negative ones to competition or spatial exclusion (but see Dormann *et al*. 2018; Blanchet *et al*. 2020). We avoid overinterpreting these species-by-species correlations here, on three grounds. First, residual correlations are strongly influenced by species prevalence. As a result, they cannot be interpreted as interaction strengths or compared across species and communities (Zurell *et al*. 2018; Barbier *et al*. 2025). They may even take either sign for asymmetric interactions, such as predation. Second, only the community-wide distribution of interactions is robustly estimable, and the net effect of one species on another depends on which other species are present (Barbier *et al*. 2025). Both concerns are sharpened in a depauperate, low-occupancy assemblage, such as ours. Third, with a single latent variable, residual correlations are fully determined by the species loadings on that axis, so the two groups in Fig. 4 reflect one shared unmeasured gradient rather than independent pairwise associations. At that community-wide level, our matrix indicates a residual signal attributable to some shared driver we did not measure. A parsimonious and often overlooked candidate for such a driver is matching habitat choice (*sensu* Edelaar *et al*. 2008), non-random, phenotype-dependent oviposition by adults that pre-structures the larval pool before any larval filter acts. Our previous work (Provete *et al*. 2014) argued exactly this for an Atlantic Forest tadpole metacommunity, treating pond morphology and canopy cover as adult-detectable cues. We therefore interpret the residual groups not as specific larval-stage interactions, but as a modest, unresolved association signal that only adult-stage sampling or oviposition-choice experiments could attribute to biotic interaction *versus* shared habitat selection.

Our study has three important limitations. First, our data set had complete trait and abundance records for only 11 species in 28 occupied ponds, after excluding one singleton, and local richness (median 2, maximum 6 species) is at the lower edge of what trait-based assembly analyses can resolve. Because sample coverage was nearly complete in most ponds (Fig. S2), this low richness seems to be a structural feature of *terra firme* Amazonian frog assemblages, which are characteristically depauperate at the pond scale (Almeida *et al*. 2015; Garey *et al*. 2023). The limited power of the trait-spacing tests follows directly from this constraint, which also prevented us from fitting per-species random slopes. Moreover, several species occurred in only one to three ponds, so their species-specific parameters are imprecise, although the conclusions held when the singleton was included (Table S2). Second, our trait matrix carries one species-level mean per trait, so we cannot quantify the intraspecific dimension that often can account for about a third of trait variance in tadpole metacommunities (Jordani *et al*. 2019; Dalmolin *et al*. 2020); the latent-variable-driven species may partly reflect this unresolved within-species variability. Third, all ponds were sampled within a single campaign window, so inter-annual variation in hydroperiod, rainfall, and composition (Gómez-Rodríguez *et al*. 2010; Knauth *et al*. 2018) is not captured; the seven-year record of Werner *et al*. (2007) documented annual species turnover of 0.52 and showed connectivity raising rather than damping it, and the association-driven species here may be exactly those whose distributions track such inter-annual hydrological variation.

These strands cohere under a layered interpretation of metacommunity assembly (Michel 2011; Jordani *et al*. 2019; Pelinson *et al*. 2022; Garey *et al*. 2023), in which four mechanisms act on different facets of the trait–environment relationship: (i) local abiotic filters set which trait combinations are viable, a layer expressed here most clearly in the effect of depth on tadpole body shape; (ii) space and connectivity set which viable combinations are accessible, expressed here through pond closeness centrality, which modulated species responses through body shape and accounted for 11.9% of the explained variance, on average; (iii) plasticity sets how much of that viable space a single species can occupy as conditions change, the layer Jordani *et al*. (2019), Dalmolin *et al*. (2020) and Van Buskirk (2017) place at roughly a third of trait variance and that our species-mean data can only conjecture within the latent variable; and (iv) patch dynamics adds the temporal turnover (Werner *et al*. 2007) that our single snapshot cannot capture. Under this interpretation, the habitat filter on body-shape PC1 is the layer best aligned with the dominant filter at our spatial scale, whereas the heterogeneous internal structure seems to be the joint signature of the remaining layers, which cannot be separated with these data. We hope the internal-structure heterogeneity we explored here shifts the central question of what governs tadpole distributions away from a single metacommunity-wide answer and towards a species-by-species one.

## Acknowledgements

We thank the SISBiota Brazilian-Tadpoles project team for the collaborative field effort that produced the dataset analysed here, and the staff of the Reserva Biológica do Uatumã (ICMBio) for logistical support during sampling. Instituto Chico Mendes de Conservação da Biodiversidade (ICMBio) provided collection permits (# 29197). This work is dedicated to Marcelo Menin, a dear colleague and friend lost to COVID-19 during the humanitarian crisis in Manaus. He is deeply missed.

## AI Use Disclosure

We used Claude (Anthropic; Opus 4.6 and Opus 5.5) as a research assistant for code refactoring of the R/Quarto analysis pipeline, discussion of modelling choices, and drafting and revising English-language scientific prose for the Introduction, Methods, Results, Discussion and Abstract; Consensus (https://consensus.app/), Undermind (https://undermind.ai/) and LeapSpace as AI-mediated literature-search and synthesis tools for the Introduction and Discussion. All AI-suggested content, code, and references were reviewed, verified against primary sources, and revised or rewritten by the authors, who take full responsibility for the integrity of the work. This disclosure follows the COPE position statement on authorship and AI tools (February 2023), Wiley’s *AI guidelines for researchers*, and CNPq’s *Portaria n° 2.664/2026*.

## Author Contributions

**Conceptualization:** D.B.P., M.V.G., D.C.R.-F. **Methodology, Software, Formal analysis, Visualization, Writing — original draft:** D.B.P**. Investigation and Data curation: R.J.P., M.V.G.**, M.M., D.C.R.-F. **Validation:** D.B.P., M.V.G. **Resources and Project administration:** M.M., D.C.R.-F. **Funding acquisition:** D.C.R.-F. **Writing — review & editing: D.B.P., R.J.P., M.V.G., D.C.R.-F. All** authors read and approved the final manuscript.

## Data Availability Statement

The complete analytical pipeline (Quarto document) and the data sets underlying all reported results are publicly available in a citable Zenodo archive (https://doi.org/10.5281/zenodo.24662991; Provete et al. 2026).

## Ethics Statement

All field collections at the Reserva Biológica do Uatumã (REBIO Uatumã) were conducted under permit issued by ICMBio/SISBIO, permit number 29197. Tadpole identification and morphometry were carried out following the SISBiota Brazilian-Tadpoles standard protocol (Garey *et al*. 2023). The authors complied with all applicable national and institutional guidelines for the use of amphibians in research.

---

**Figure S1.**
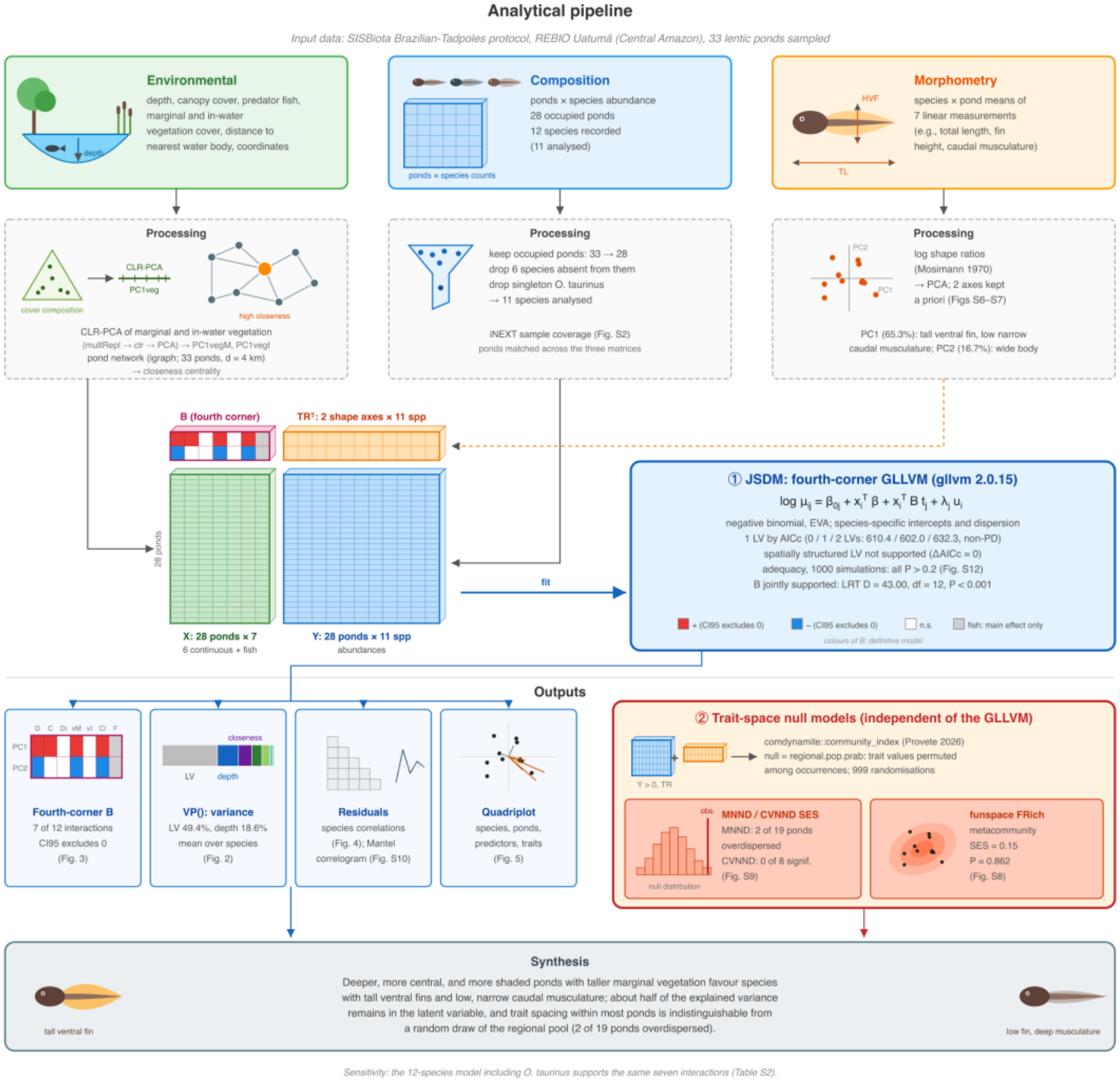
Analytical pipeline of the study. The three SISBiota data sets (environmental descriptors, pond × species abundances, and species × pond morphometric means) were processed into the predictor matrix X (28 ponds × 7 predictors), the abundance matrix Y (28 ponds × 11 species), and the trait matrix TR (11 species × 2 body-shape axes), which entered the fourth-corner generalised linear latent variable model (box 1). The trait-space null models (box 2) were run independently of that model. Cells of the matrix B show the sign of each trait–environment interaction in the definitive model: red, positive with a 95% confidence interval excluding zero; blue, negative with a 95% confidence interval excluding zero; white, interval including zero; grey, predator fish entered as a main effect only. Notice that the miniature output panels are schematic, except the matrix B, the variance partitioning bar, and the quadriplot, which approximately reproduce the fitted values shown in Figs 2, 3, and 5 of the main text.

**Figure S2.**
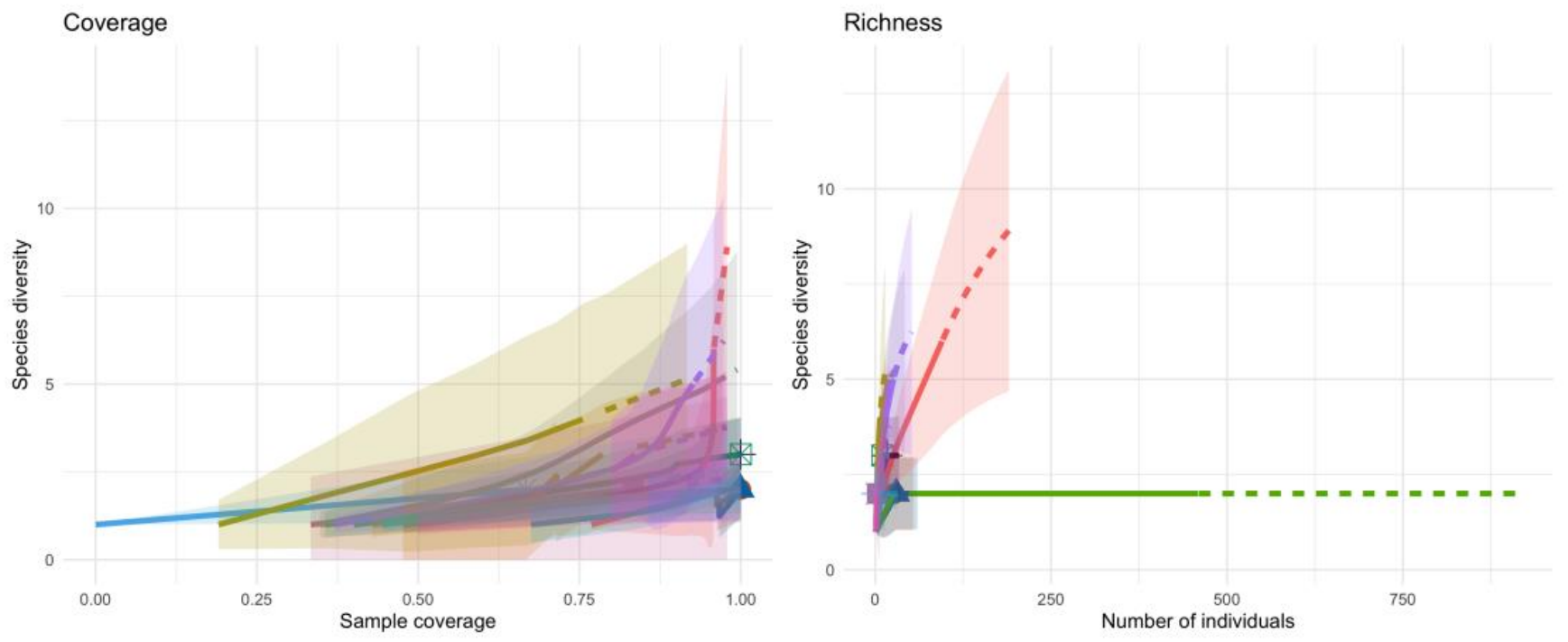
Sample coverage and rarefaction–extrapolation curves of species richness (Hill number *q* = 0) for the occupied ponds of the Uatumã Biological Reserve, computed with the iNEXT R package (Hsieh *et al*. 2016) with 100 bootstrap replicates. Only the 11 analysed species are included, and ponds with fewer than two species cannot be rarefied and are omitted. Notice that coverage approaches one in most ponds, indicating near-complete sampling.

**Figure S3.**
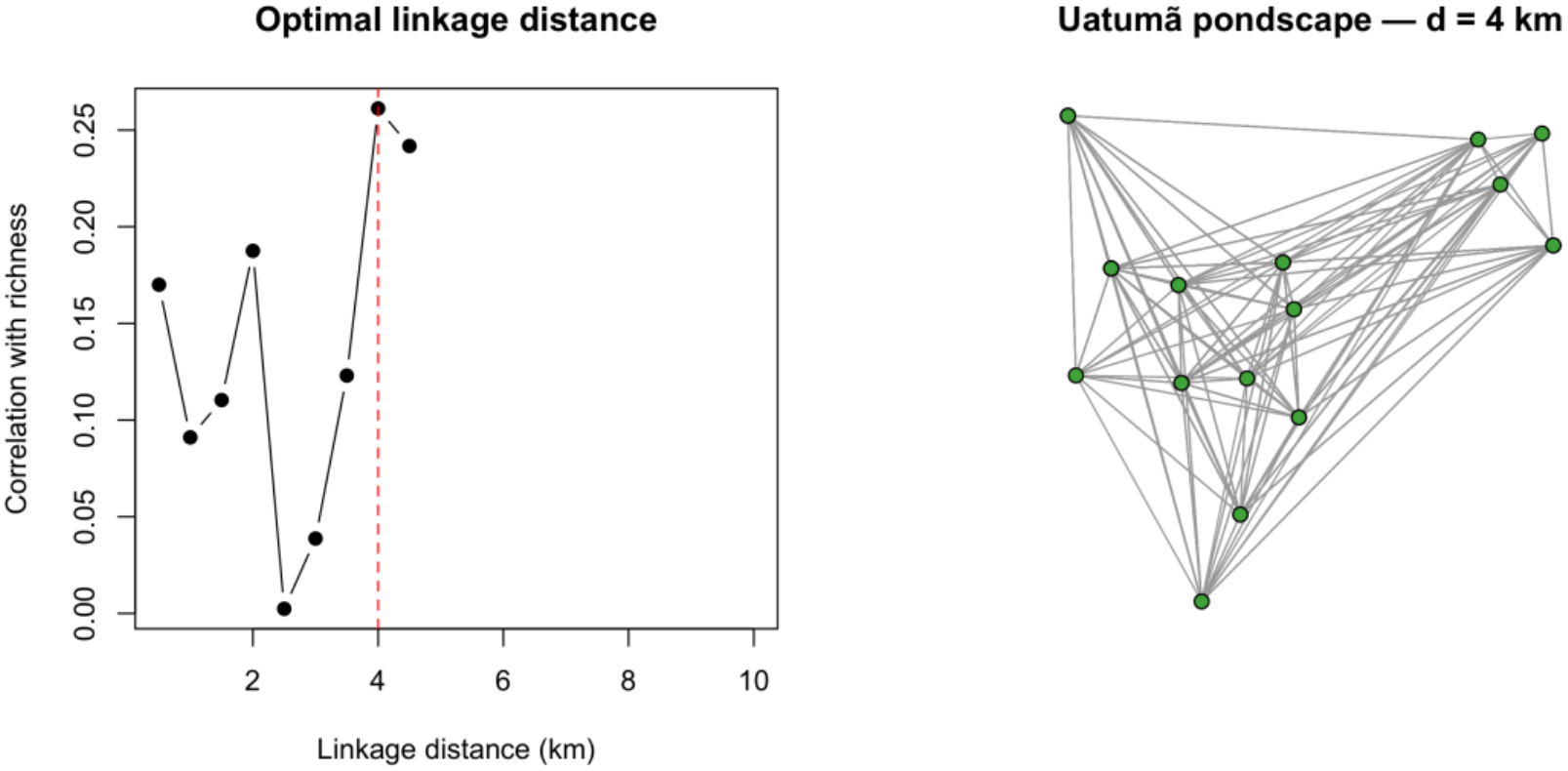
Selection of the linkage distance used to build the pond network. Left: Pearson correlation between pond closeness centrality and tadpole species richness across linkage distances from 0.5 to 10 km (steps of 0.5 km); the dashed line marks the distance that maximised the correlation (*d* = 4 km, *r* = 0.26). No correlation is shown beyond 4.5 km, because at those distances every pond is linked to all others and closeness centrality no longer varies among ponds. Right: the network of the 33 sampled ponds at *d* = 4 km; the 33 ponds occupy 15 distinct GPS fixes, so co-located ponds are drawn as a single node. Notice that the correlation varies irregularly across thresholds and that the network is nearly complete at the selected distance, which is why closeness centrality is interpreted as a coarse index of pond isolation.

**Figure S4.**
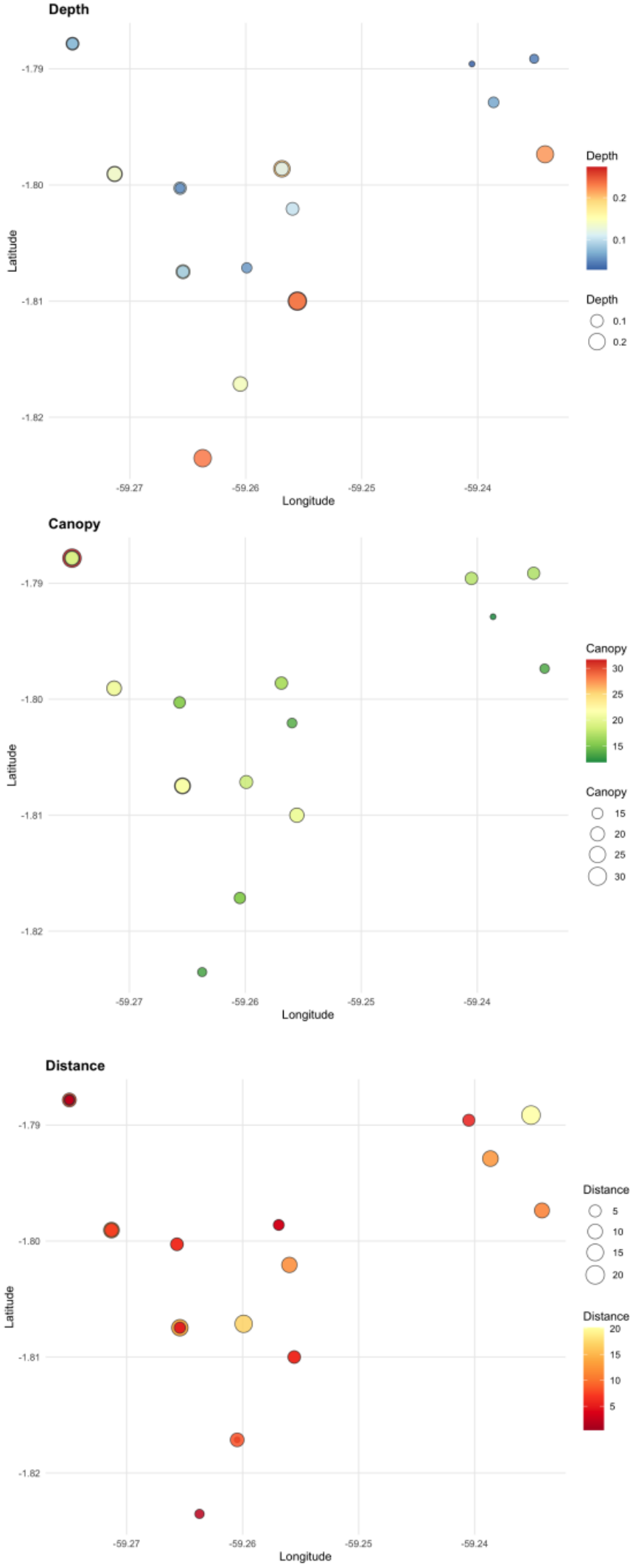
Maps of the continuous environmental predictors across the 28 occupied ponds: (a) pond depth, (b) canopy cover, and (c) distance to the nearest permanent water body. Symbol size and colour show the value of the variable in each pond. Several ponds share the same GPS fix and therefore overlap.

**Figure S5.**
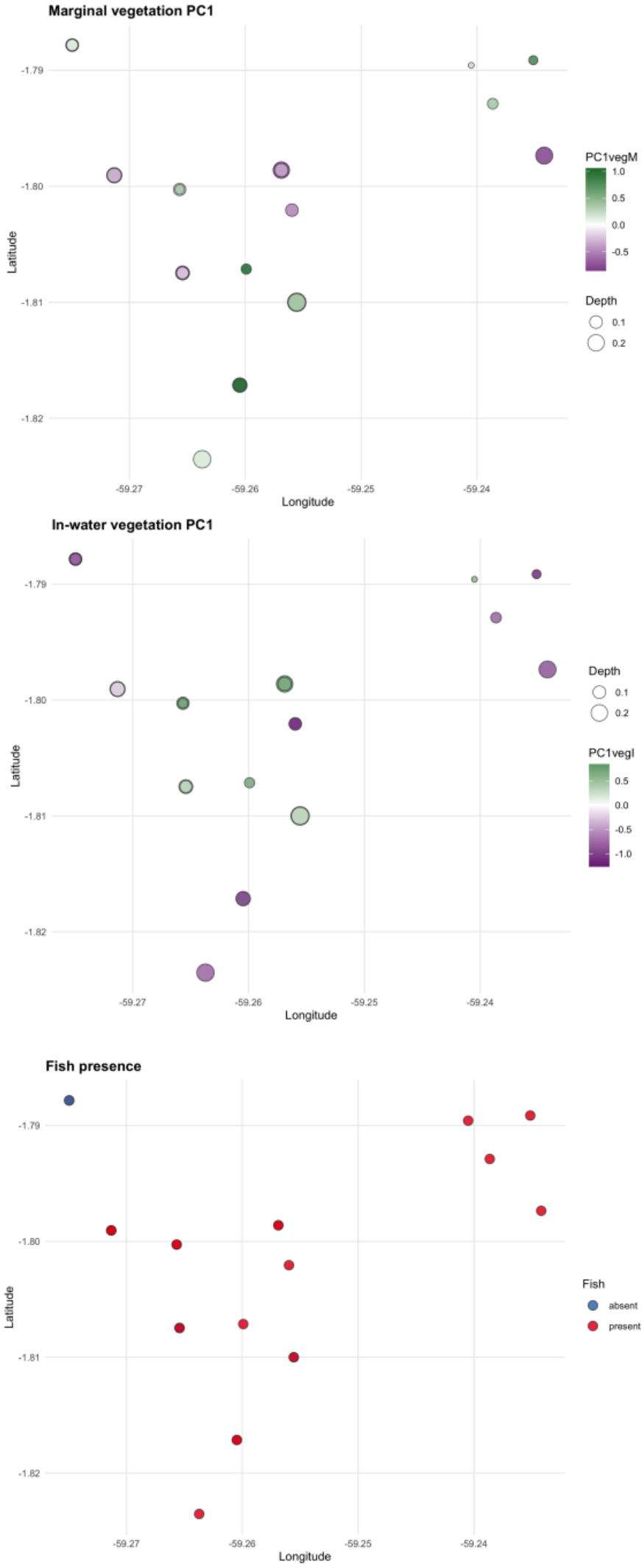
Maps of (a) the first axis of the CLR-PCA of marginal vegetation (PC1vegM), (b) the first axis of the CLR-PCA of in-water vegetation (PC1vegI), and (c) predator fish presence across the 28 occupied ponds. In (a) and (b), colour diverges at zero and symbol size is proportional to pond depth. Zeros in the vegetation compositions were replaced by multiplicative simple imputation before the centred log-ratio transformation (Martín-Fernández *et al*. 2003).

**Figure S6.**
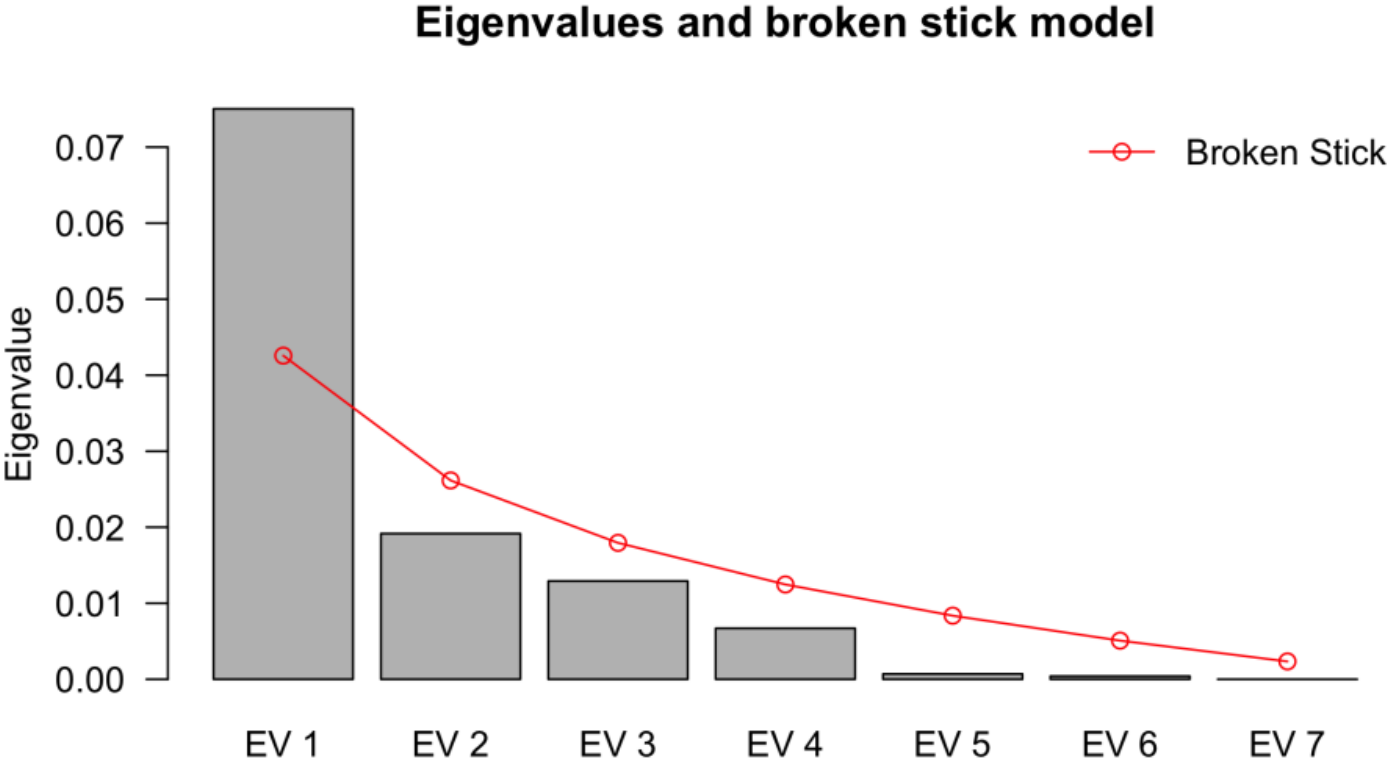
Broken-stick screeplot of the PCA of log-shape ratios computed from the seven body-and-tail traits of the 11 analysed species. Bars are the observed eigenvalues, and the line shows the broken-stick expectation (Peres-Neto *et al*. 2005). Only the first PC (65.3% of the variance) exceeded the broken-stick expectation; the second PC (16.7%) was retained a priori, so that two independent shape axes could be tested in the trait-environment model.

**Figure S7.**
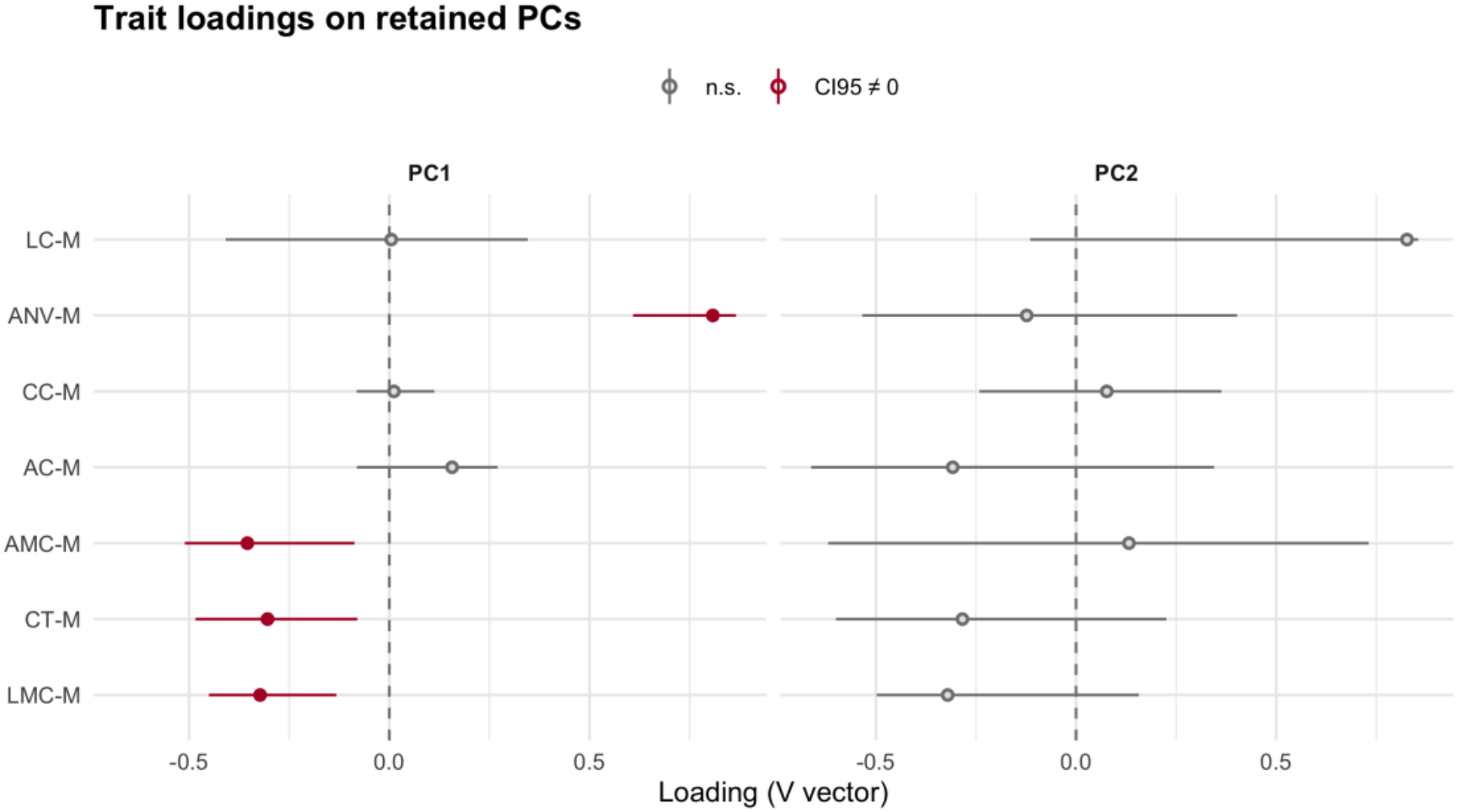
Trait loadings on the two retained body-shape PCs with 95% bootstrap confidence intervals (1,000 resamples of species, with signs aligned to the observed solution; Peres-Neto *et al*. 2003). Filled red symbols mark loadings whose interval excludes zero. Notice that the height of the ventral fin loads positively and the height and width of the caudal musculature and total length load negatively on PC1, whereas no loading on PC2 is significant. Trait abbreviations follow the SISBiota protocol: ANV, height of the ventral fin (HVF); AMC, height of the caudal musculature (HCM); LMC, width of the caudal musculature (WCM); CT, total length (TL); AC, body height (BH); CC, body length (BL); LC, body width (BW).

**Figure S8.**
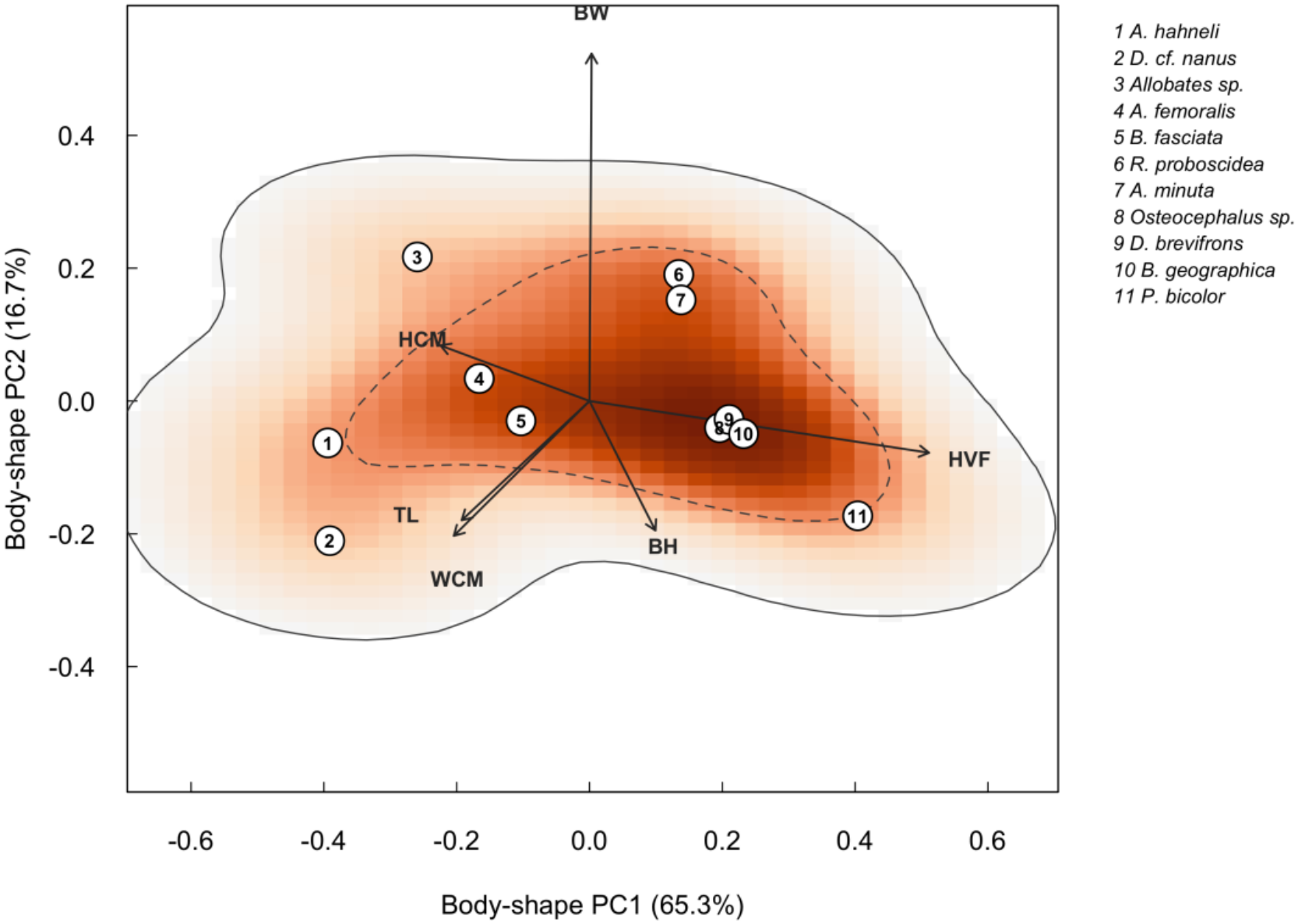
Functional space of tadpole body shape estimated with the funspace R package (Carmona *et al*. 2024) on the first two PCs of the log-shape ratios. Colour shows the probability density of species occurrence, solid and dashed lines are the 95% and 50% quantiles of that density, arrows are trait loadings (|loading| ≥ 0.15), and numbered points are the 11 species identified in the key. Notice that the species spread across the space without forming clear clusters

**Figure S8B.**
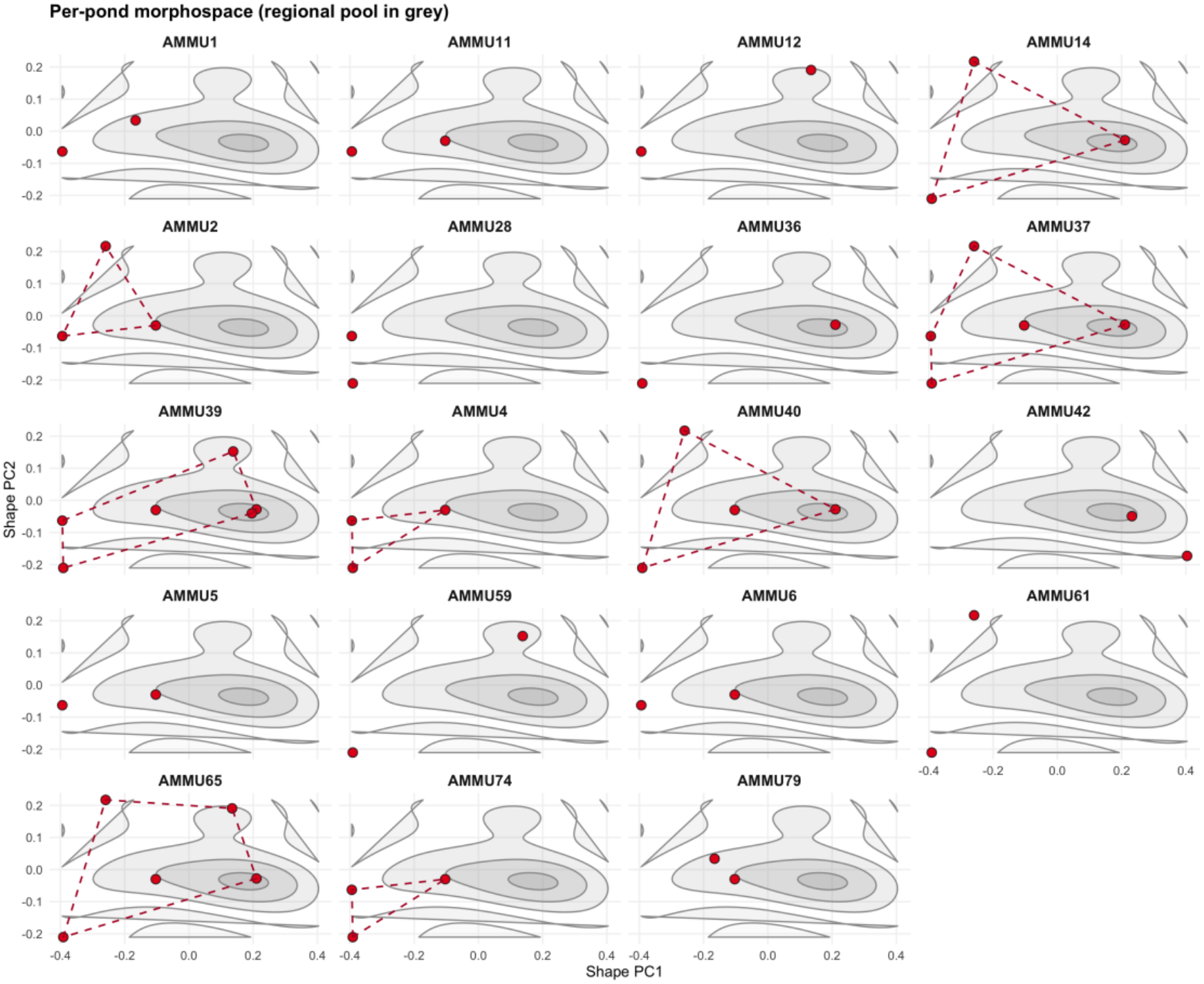
Per-pond morphospace panels for the 19 ponds with at least two analysed species. Grey shading shows the two-dimensional kernel density of the regional pool of 11 species, red points are the species present in the focal pond, and red dashed polygons are the convex hulls of ponds with three or more species. Axes are identical across panels.

**Figure S9.**
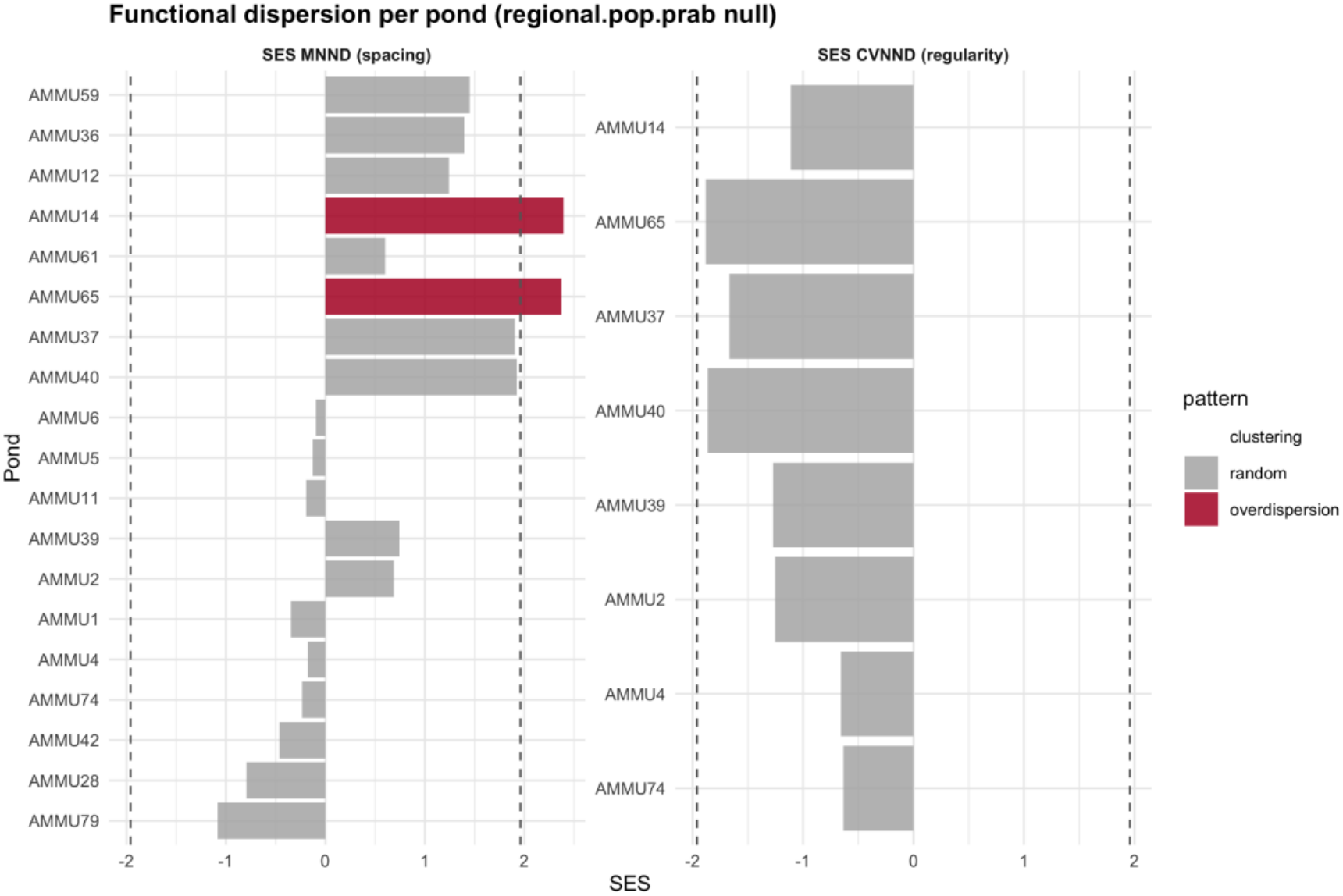
Standardised effect sizes (SES) of the mean nearest-neighbour distance (MNND) in body-shape space for the 19 ponds with at least two analysed species, computed with the comdynamite R package (Provete 2026). The null distribution was built with the regional.pop.prab null model, in which the trait values of all species occurrences were permuted among occurrences in 999 randomisations, so that pond richness and species occupancy were kept. Dashed lines mark SES = ±1.96. Notice that only two ponds, AMMU14 (SES = 2.39) and AMMU65 (SES = 2.37), lie outside these limits, both in the overdispersed direction.

**Figure S10.**
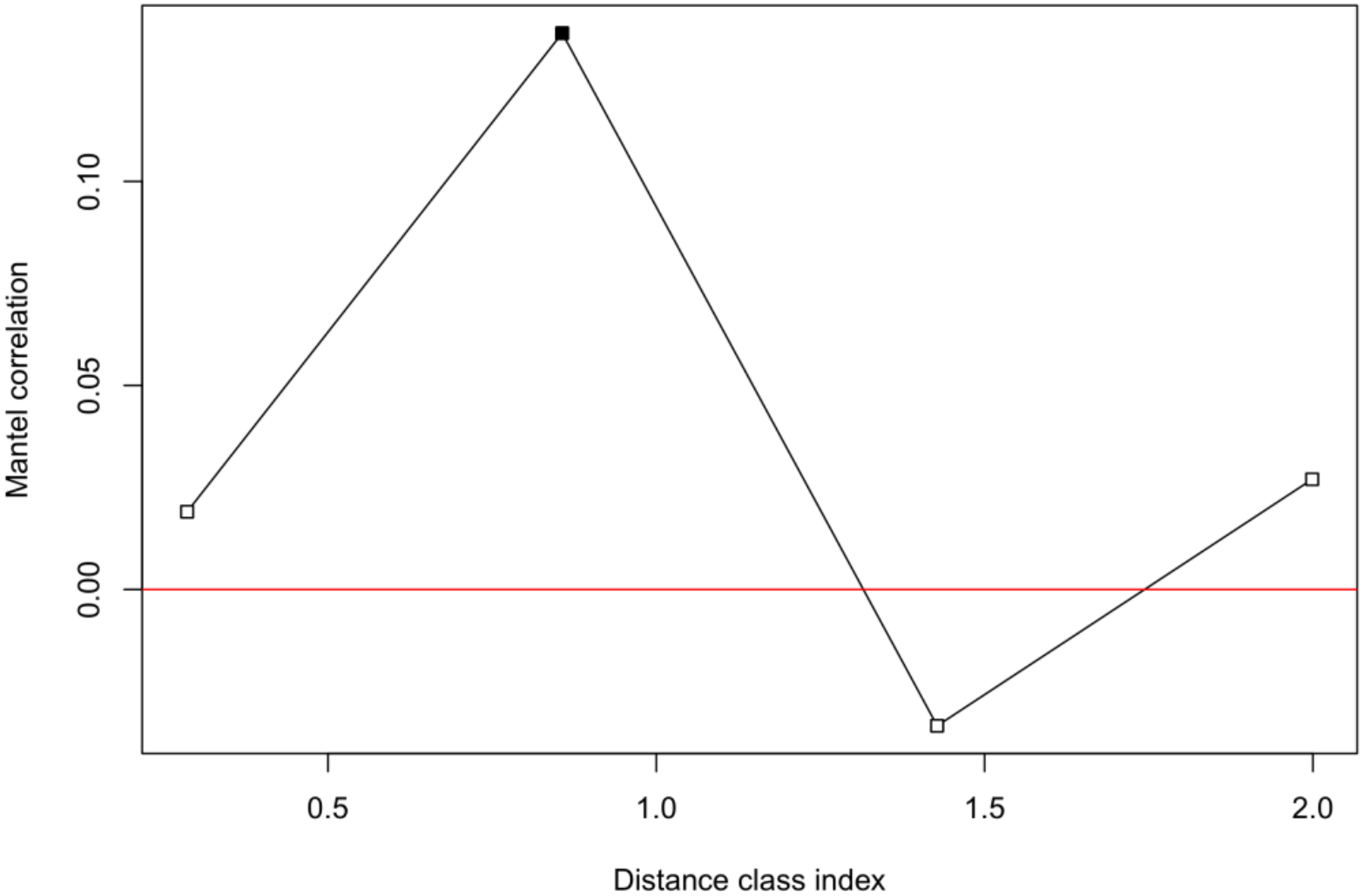
Mantel correlogram of the residuals of the fourth-corner model against geodesic distance between ponds (eight distance classes; vegan R package). Residual dissimilarity was computed as the Euclidean distance between the absolute residual vectors of each pair of ponds. Notice that no distance class shows a significant Mantel correlation, so the residuals show no spatial autocorrelation.

**Figure S11.**
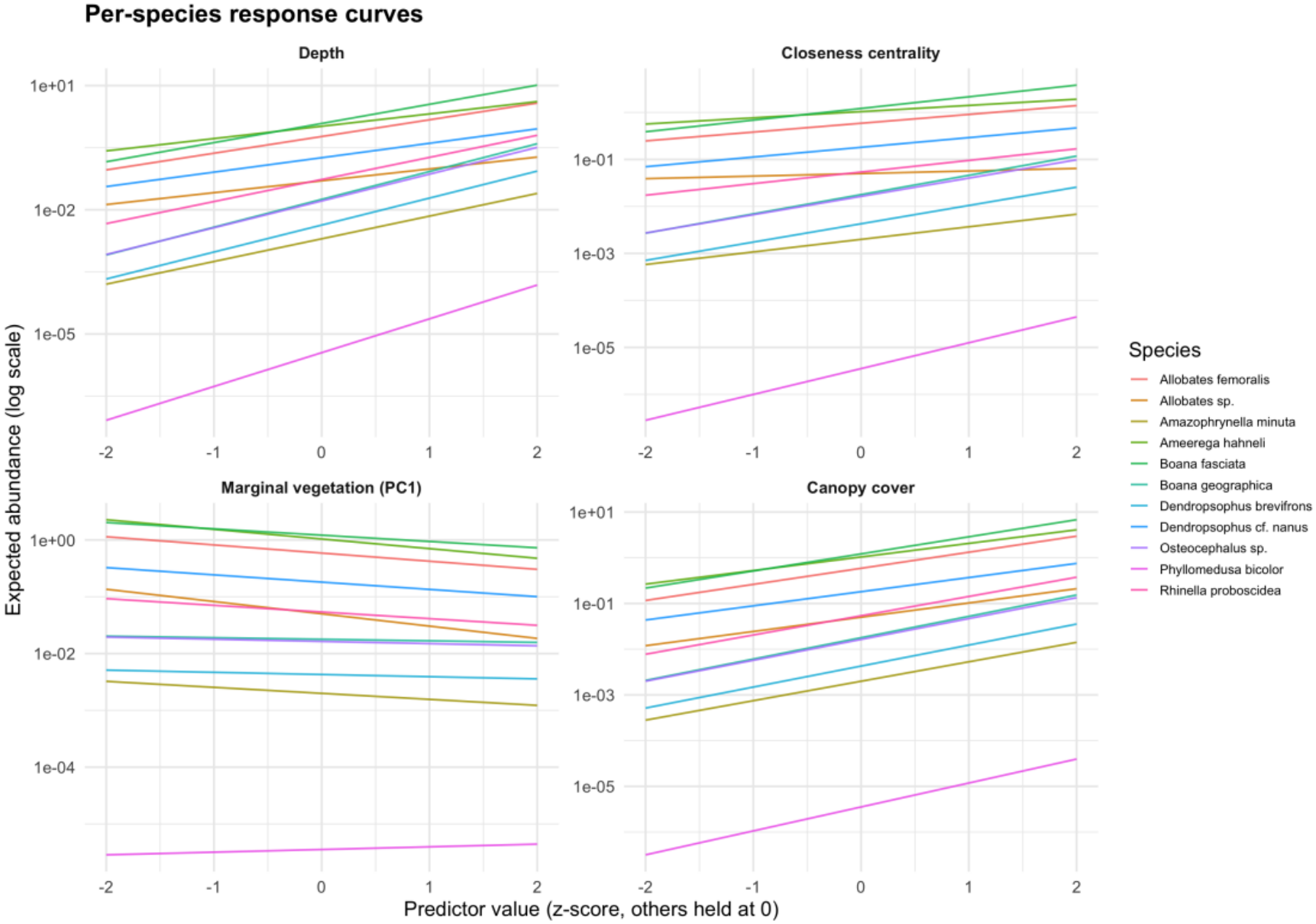
Predicted abundance of each species along the four predictors with supported trait-environment interactions (pond depth, closeness centrality, marginal vegetation, and canopy cover), on a log scale. Each predictor varies across ±2 standard deviations, with the other continuous predictors held at their mean and predator fish presence at its reference level. Curves combine the species intercept, the common slope, and the deviation predicted from the body-shape scores of each species. Notice that the slopes differ among species, being steepest for species at the high end of body-shape PC1.

**Figure S12.**
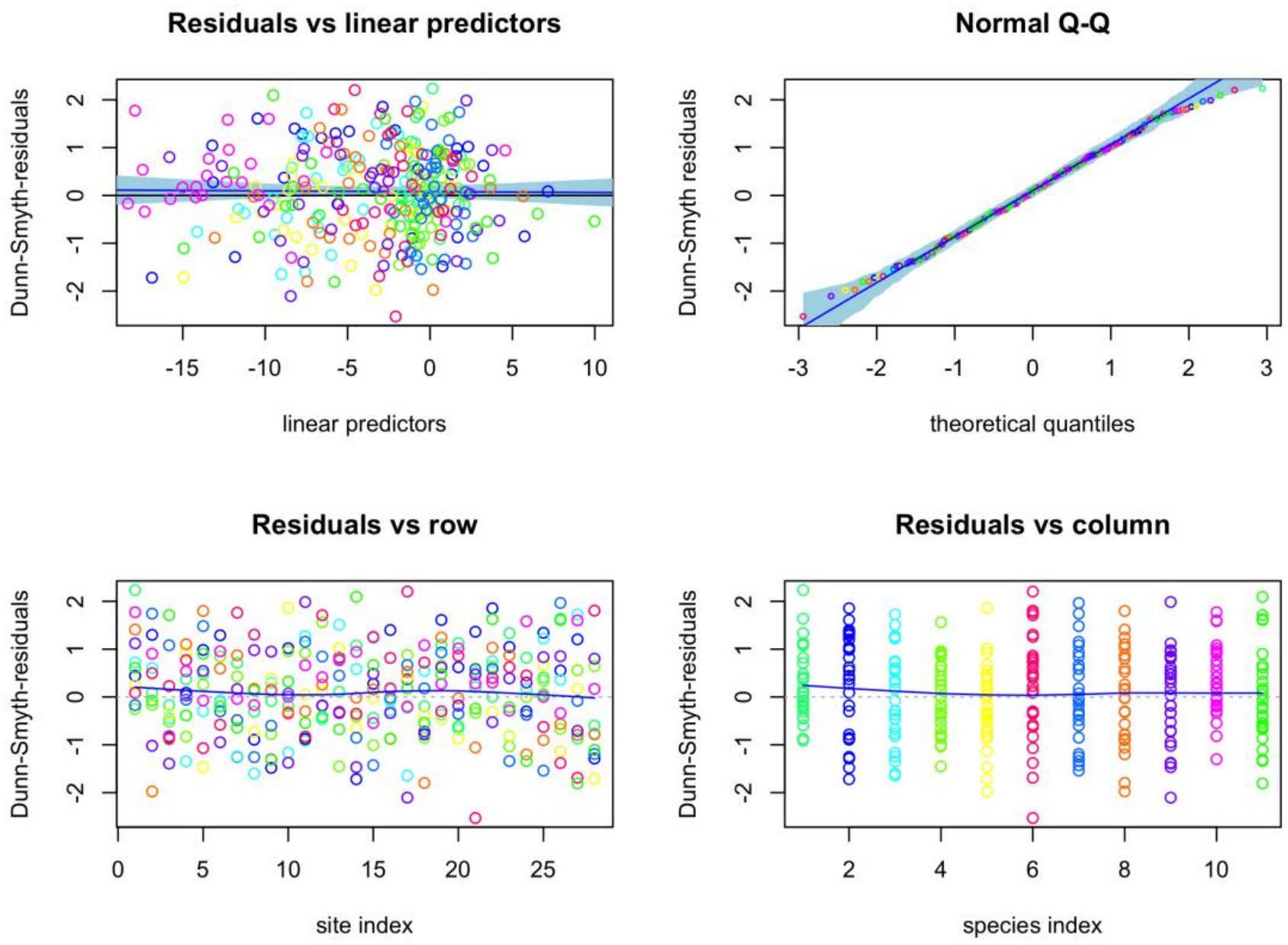
Residual diagnostic panel of the fourth-corner model, produced by the gllvm R package: Dunn–Smyth residuals against (a) the linear predictor, (c) the pond index, and (d) the species index, and (b) normal quantile plot of the residuals with its simulation envelope. Notice the absence of trends in (a), (c), and (d) and the close match to the normal quantile line in (b).

**Figure S13.**
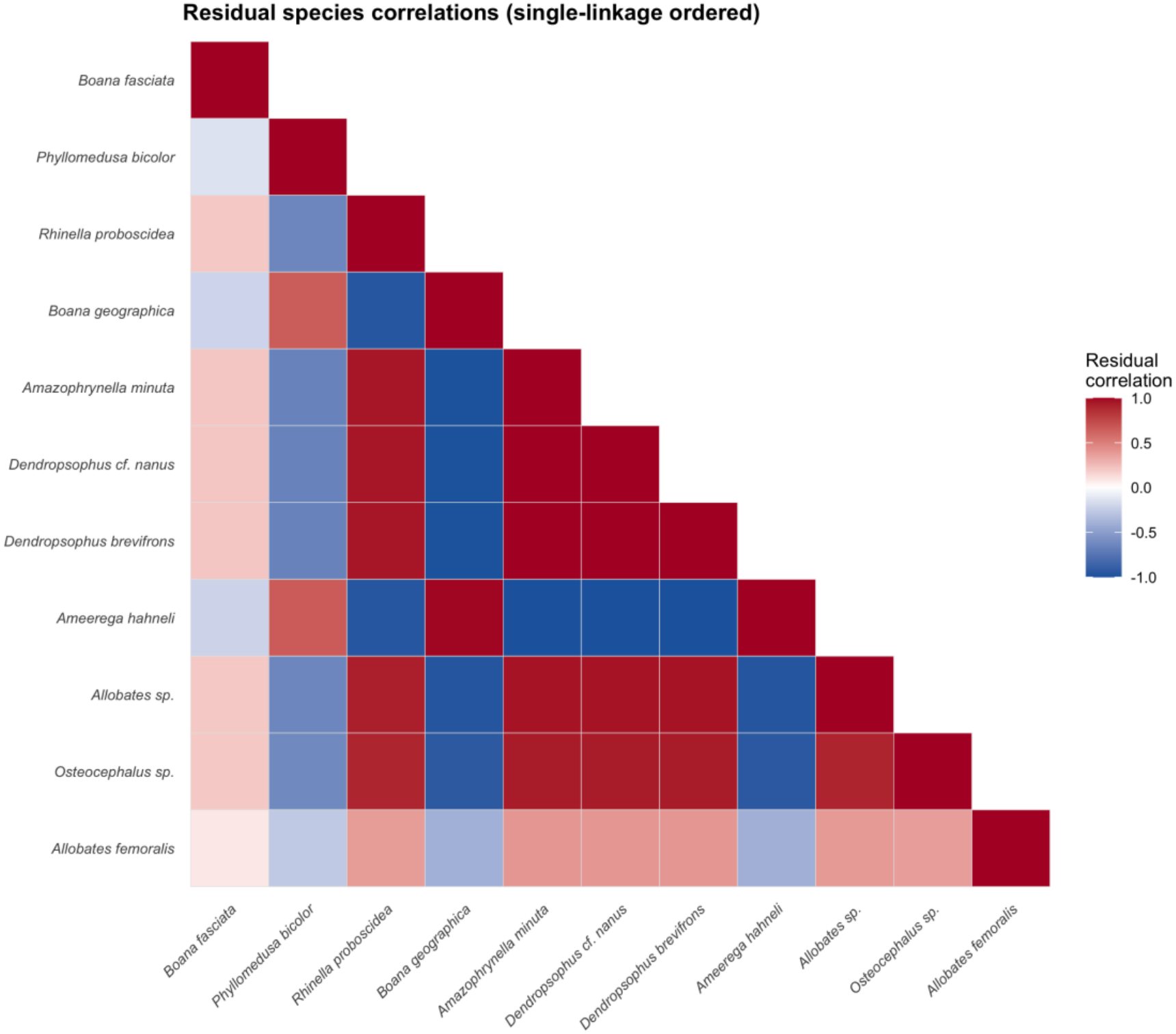
Full matrix of the residual species-by-species correlations of the fourth-corner model, derived from its single latent variable, with species ordered by single-linkage clustering on |r|. Red cells mark positive and blue cells negative correlations. Fig. 4 of the main text shows the same correlations as a network of the 36 species pairs with |r| ≥ 0.5. Notice that all 19 weak correlations omitted from that network (|r| ≤ 0.40) involve *Allobates femoralis* or *Boana fasciata*.

**Table S1.** Trait loadings on the two retained body-shape PCs, with 95% bootstrap confidence intervals (1,000 resamples; Peres-Neto *et al*. 2003). Within each PC, traits are sorted by absolute loading. An asterisk marks an interval that excludes zero.

| PC | Trait | Loading | Lower 95% CI | Upper 95% CI |  |
|---|---|---|---|---|---|
| PC1 | Height of the ventral fin (HVF) | 0.808 | 0.609 | 0.866 | * |
| PC1 | Height of the caudal musculature (HCM) | −0.355 | −0.511 | −0.087 | * |
| PC1 | Width of the caudal musculature (WCM) | −0.323 | −0.451 | −0.132 | * |
| PC1 | Total length (TL) | −0.304 | −0.484 | −0.080 | * |
| PC1 | Body height (BH) | 0.157 | −0.081 | 0.271 |  |
| PC1 | Body length (BL) | 0.012 | −0.082 | 0.113 |  |
| PC1 | Body width (BW) | 0.005 | −0.409 | 0.346 |  |
| PC2 | Body width (BW) | 0.827 | −0.114 | 0.855 |  |
| PC2 | Width of the caudal musculature (WCM) | −0.321 | −0.498 | 0.157 |  |
| PC2 | Body height (BH) | −0.308 | −0.662 | 0.345 |  |
| PC2 | Total length (TL) | −0.284 | −0.599 | 0.225 |  |
| PC2 | Height of the caudal musculature (HCM) | 0.132 | −0.619 | 0.731 |  |
| PC2 | Height of the ventral fin (HVF) | −0.123 | −0.534 | 0.402 |  |
| PC2 | Body length (BL) | 0.077 | −0.241 | 0.363 |  |

**Table S2.** Trait-environment interaction coefficients of the fourth-corner model refitted with all 12 species (28 ponds × 12 species), including the singleton *Osteocephalus taurinus*. The model has the same specification as the one in the main text (negative binomial, species-specific intercepts and dispersion, one latent variable). It converged with a positive-definite covariance matrix, and the interactions were jointly significant (likelihood-ratio test, *D* = 42.87, *df* = 12, *P* < 0.001). Averaged over species, the latent variable accounted for 48.6% of the explained variance, followed by depth (19.2%), closeness centrality (11.1%), canopy cover (9.6%), marginal vegetation (7.9%), in-water vegetation (2.9%), distance to the nearest permanent water body (0.7%), and predator fish presence (< 0.1%). An asterisk marks a 95% Wald confidence interval that excludes zero. Notice that the same seven interactions are supported as in the model without the singleton.

| Interaction | Estimate | SE | Lower 95% CI | Upper 95% CI |  |
|---|---|---|---|---|---|
| Depth × PC1 | 1.350 | 0.240 | 0.881 | 1.820 | * |
| Depth × PC2 | −0.735 | 0.360 | −1.440 | −0.029 | * |
| Canopy × PC1 | 0.571 | 0.231 | 0.119 | 1.020 | * |
| Canopy × PC2 | −0.095 | 0.302 | −0.687 | 0.497 |  |
| Distance × PC1 | −0.274 | 0.292 | −0.847 | 0.299 |  |
| Distance × PC2 | 0.135 | 0.309 | −0.470 | 0.740 |  |
| PC1vegM × PC1 | 0.540 | 0.205 | 0.139 | 0.941 | * |
| PC1vegM × PC2 | −0.673 | 0.303 | −1.270 | −0.079 | * |
| PC1vegI × PC1 | 0.174 | 0.234 | −0.284 | 0.631 |  |
| PC1vegI × PC2 | 0.501 | 0.368 | −0.221 | 1.220 |  |
| Closeness × PC1 | 0.991 | 0.360 | 0.285 | 1.700 | * |
| Closeness × PC2 | −1.090 | 0.399 | −1.870 | −0.311 | * |

**Table S3.** Loadings of the vegetation categories on the first two axes of the CLR-PCAs of marginal and in-water vegetation cover, computed for the 33 sampled ponds after multiplicative replacement of zeros. Only the first axis of each PCA entered the fourth-corner model (PC1vegM and PC1vegI); the second axis is shown for completeness. Categories absent or nearly absent at Uatumã (marginal: no vegetation; in-water: floating and shrubby vegetation) were dropped before the analysis.

| Stratum | Category | PC1 | PC2 |
|---|---|---|---|
| Marginal (PC1 38.7%, PC2 28.8%) | Creeping herbs | −0.560 | −0.032 |
|  | Erect herbs | −0.474 | −0.221 |
|  | Shrubs | 0.289 | 0.765 |
|  | Trees | 0.149 | 0.086 |
|  | Cattail (*Typha* spp.) | 0.596 | −0.598 |
| In-water (PC1 58.1%, PC2 20.0%) | No vegetation | 0.888 | −0.085 |
|  | Submerged | −0.207 | 0.305 |
|  | Erect herbs | −0.202 | −0.369 |
|  | Trees | −0.321 | −0.539 |
|  | Cattail (*Typha* spp.) | −0.159 | 0.688 |

